# Inflammatory Stress Reshapes the Proteome and Drives α-Synuclein C-terminal Truncation, Post-Translational Modification, and Aggregation in Multiple System Atrophy

**DOI:** 10.64898/2026.12.21.775873

**Authors:** Sinead Greally, Hou Feng, Long Cheng, Deeptarup Biswas, Jie Xue, Jason Saturno, Mukesh Kumar, Elisabeth S. Lawton, Sabina Berretta, Hanno Steen, Judith A. Steen

**Author notes:** Corresponding author: Judith Steen. Contributed equally to the manuscript (Sinead Greally, Hou Feng).

## Abstract

Multiple system atrophy (MSA) is a rapid, fatal neurodegenerative movement disorder in which α-synuclein accumulates within oligodendrocytes as glial cytoplasmic inclusions. α-Synuclein derived from MSA brains exhibits more potent seeding activity than that from other synucleinopathies, likely driving rapid clinical progression. Although neuroinflammation is a prominent hallmark of MSA, how inflammatory stress remodels the proteome and shapes α-synuclein post-translational modifications, cleavage, and aggregation remains unknown. Quantitative mass spectrometry of the sarkosyl-insoluble proteome in cortical and cerebellar tissue from MSA patients (n=17) and age-matched controls (n=28) revealed extensive differences in the MSA cortex, with elevated STAT1 and enrichment of inflammatory pathways. Insoluble α-synuclein in matching cerebellar MSA tissues was ubiquitinated at K21 and K23. Across both regions, α-synuclein cleavage in MSA was reduced across the N-terminal and NAC domains but largely preserved along the C-terminal tail, consistent with structural and cell-based studies showing that this region remains disordered and accessible. To test whether inflammatory stress alters α-synuclein aggregation and processing, HEK293T α-synuclein FRET biosensor cells were transfected with MSA insoluble seeds and treated with pro-inflammatory cytokines. Cytokine exposure amplified MSA-seeded aggregate burden by 27-fold, increased ubiquitination of α-synuclein, and redirected its cleavage towards the C-terminus. Systemic lipopolysaccharide challenge of transgenic MBP-hαSyn MSA mice extended these effects *in vivo*, with selective exacerbation of cortical proteome remodeling, increased α-synuclein S129 phosphorylation, and accumulation of pS129-positive inclusions. Cortical α-synuclein cleavage shifted away from the N-terminus towards the C-terminus. Together, these results demonstrate that inflammatory stress promotes pathogenic α-synuclein remodeling and aggregation in MSA, facilitating C-terminal truncation and modification. Targeting these inflammatory and proteolytic processes may provide therapeutic strategies across the synucleinopathies.

## Introduction

Multiple system atrophy (MSA) is a rapidly progressive and fatal neurodegenerative disease characterized by autonomic failure, motor impairment, and prominent oligodendroglial cytoplasmic inclusions containing aggregated α-synuclein (1). Classified alongside Parkinson’s disease (PD) and dementia with Lewy bodies (DLB) as a primary synucleinopathy, MSA exhibits the most aggressive clinical trajectory, with a mean survival of only 6 to 10 years from symptom onset (2–8). Despite this severity and MSA’s orphan status, no disease-modifying therapies exist, and the mechanisms driving its accelerated progression remain unresolved (9).

The marked virulence of MSA has been linked to the unique conformational properties of its disease-associated assemblies. Structural and seeding studies demonstrate that MSA-derived α-synuclein seeds possess significantly higher seeding potency and distinct strain properties compared to those from PD or DLB (10–13). While strain-specific post-translational modifications (PTMs) and proteolytic truncations are recognized as key determinants of aggregation dynamics, wild-type α-synuclein overexpression alone is often insufficient to trigger pathology (10, 14–29). This indicates that extrinsic microenvironmental factors interact with host cellular pathways to shape α-synuclein strain properties and drive pathogenic structural remodeling *in vivo*.

Emerging clinical, postmortem, and experimental evidence points to neuroinflammation as a critical modulator in MSA (30). Patients with MSA exhibit prominent microglial activation and elevated pro-inflammatory cytokine levels in cerebrospinal fluid, blood, and affected brain tissue (31–36). However, whether inflammatory signaling merely reflects a secondary response to aggregate deposition or actively drives α-synuclein post-translational modification, proteolytic cleavage, and regional spread remains poorly defined. Resolving this question has been hindered by the lack of cross-species proteomic approaches that can map how inflammatory pathways remodel the insoluble proteome and reshape α-synuclein molecular states across human disease tissue and complementary cellular and *in vivo* systems.

Here, by integrating sarkosyl-insoluble proteomics of postmortem human MSA brains with a pro-inflammatory α-synuclein-CFP/YFP FRET biosensor cellular assay and systemic lipopolysaccharide (LPS) challenge in MBP-hαSyn MSA mice, we investigate the direct impact of inflammation on α-synuclein aggregation, modification, cleavage, and regional pathological recruitment. In human MSA brain tissue, proteomic dysregulation included STAT1 and chronic inflammatory pathways, correlating with α-synuclein modifications in regions of advanced pathology. *In vitro*, inflammatory stress strongly exacerbated MSA α-synuclein seed-induced aggregation, and *in vivo* it expanded established baseline pathology into less affected-regions. In biosensor cells, pro-inflammatory cytokines amplified MSA seed activity by approximately 27-fold and directed α-synuclein cleavage towards the C-terminus. In MBP-hαSyn mice, the systemic LPS challenge similarly promoted global cortical proteomic remodeling, α-synuclein S129 phosphorylation, a shift in cleavage site distribution, and anatomical expansion of pathology into forebrain regions compared with PBS-injected controls. Across all three systems, cleavage differences concentrated along the C-terminal tail, demonstrating that inflammatory stress redirects cleavage rather than increasing it generally. Together, these findings, for the first time, demonstrate that inflammatory signaling actively changes the proteome and shapes α-synuclein molecular remodeling and aggregation, thereby reinforcing the therapeutic potential of targeting neuroinflammatory pathways in MSA and related synucleinopathies (37).

## Results

### The sarkosyl-insoluble proteome of MSA brain reveals region-specific inflammatory signatures

To map the molecular and inflammatory changes accompanying regional pathological vulnerability in MSA, sarkosyl-insoluble fractions were isolated from postmortem tissue across two brain regions representing distinct points along a spatial pseudotime axis of disease progression: the cerebellum -an early-affected region characterized by advanced, heavy glial cytoplasmic inclusion burden; and the frontal cortex (Brodmann area 9, BA9) -a later affected region, reflecting milder, emerging pathology (41–43). Samples from MSA cases (n=17) and age-matched controls (CTRL, n=28) were analyzed using a high-sensitivity timsTOF Pro 2 mass spectrometer (**Supplementary Table 1; Fig. 1A**). The sarkosyl-insoluble fraction analysis specifically identifies proteins that co-aggregate with or are enriched alongside pathological inclusions across disease stages.

**Figure 1.**
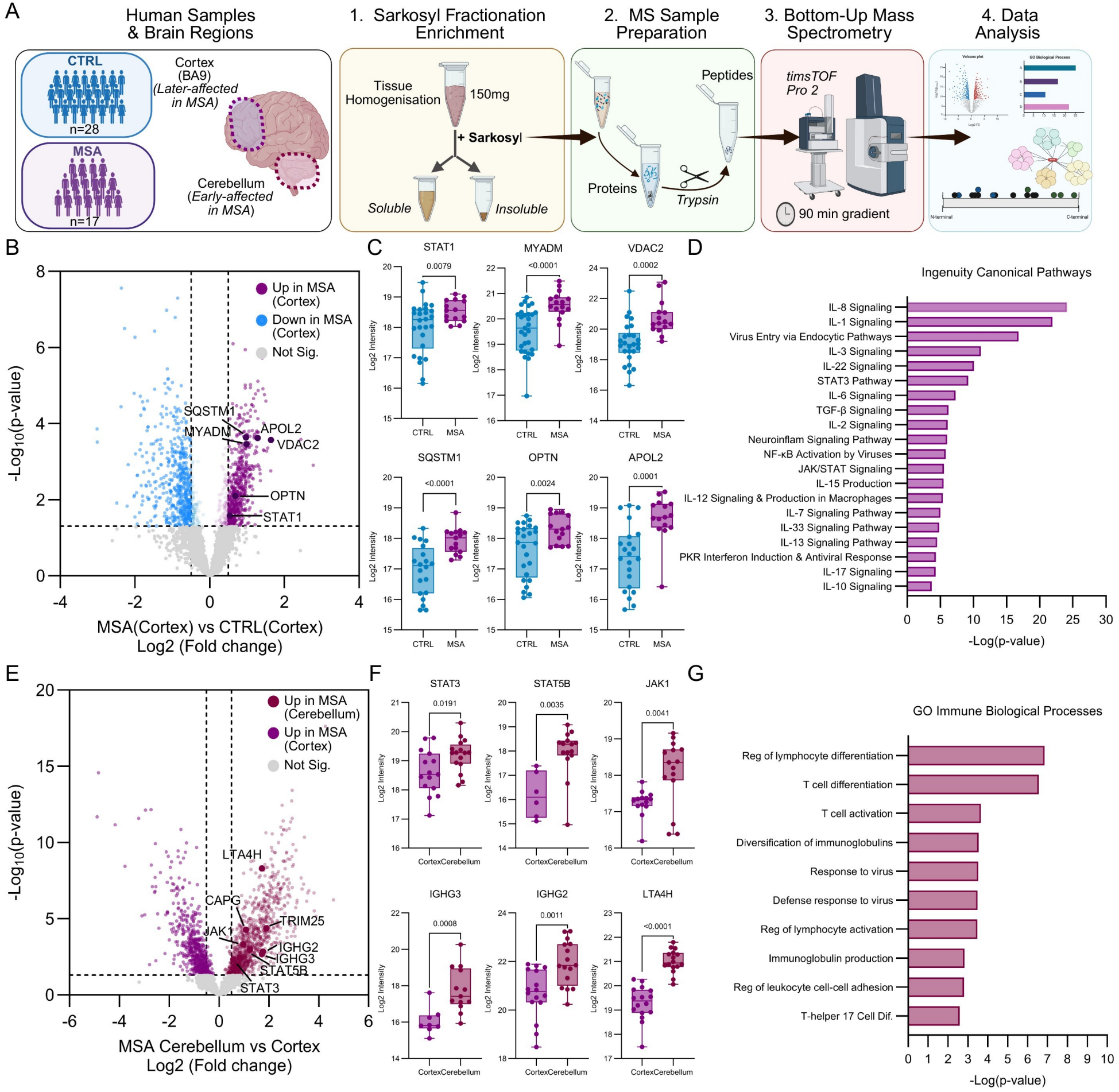
Inflammatory proteins and pathways are upregulated in the MSA cortex and cerebellum insoluble proteome. (A) Workflow of brain tissue preparation, sarkosyl fractionation, and bottom-up mass spectrometry analysis of the MSA (n=17) and CTRL (n=28) human tissue from the cortex and cerebellum. (B) Volcano plot of differential protein abundance in the sarkosyl-insoluble proteome of MSA cortex relative to control cortex. 651 proteins were upregulated and 625 downregulated, of which 308 and 322 respectively passed correction at FDR < 0.05. Proteins linked to mitochondrial stress (VDAC2), lipid transport (APOL2), aggregate clearance (SQSTM1) and inflammatory signaling (STAT1, OPTN, MYADM) are labelled. Dashed lines indicate an unadjusted -Log_10_ p-value of 1.3 (p < 0.05) and Log_2_ fold changes of < -0.5 and > 0.5. (C) Log_2_ LFQ intensities for STAT1, MYADM, VDAC2, SQSTM1, OPTN and APOL2 in insoluble CTRL (n=28) versus MSA (n=17) cortex, shown as box-and-whisker plots (medians, interquartile ranges, min-to-max whiskers, and individual values). All six proteins were significantly elevated in MSA cortex (two-tailed unpaired Student t-tests, exact p-values indicated). (D) Inflammation-modulating pathways enriched among significantly upregulated insoluble cortical proteins, identified by Ingenuity Pathway Analysis (IPA) and ranked by -Log_10_ (p-value); the 20 most significantly enriched are shown. Enrichment was led by IL-8, IL-1 and IL-3 signaling, virus entry via endocytic pathways, and the STAT3 and IL-6 pathways. (E) Volcano plot comparing the insoluble proteome of the cerebellum with the cortex within the same MSA cohort. Proteins associated with chronic and adaptive inflammation, including LTA4H, CAPG, TRIM25, JAK1, IGHG2, IGHG3, STAT3 and STAT5B, were elevated in the cerebellum. Dashed lines indicate an unadjusted -Log_10_ p-value of 1.3 (p < 0.05) and Log_2_ fold changes of < -0.5 and > 0.5. (F) Box-and-whisker plots (median, interquartile ranges, min-to-max whiskers, and individual values) of Log_2_ intensity for STAT3, STAT5B, JAK1, IGHG2, IGHG3, and LTA4H in MSA cerebellum relative to cortex. All six were significantly higher in the cerebellum (two-tailed unpaired Student t-tests, exact p-values indicated, n per group indicated by individual data points). (G) Gene Ontology (GO) enrichment analysis of immune biological processes among proteins elevated in the MSA cerebellar insoluble proteome (Benjamini-Hochberg adjusted q < 0.05), ranked by -Log_10_ p-value. Enriched terms were predominantly adaptive, including regulation of lymphocyte differentiation and activation, T cell differentiation and activation, immunoglobulin diversification and production, and antiviral responses. Created in BioRender. https://BioRender.com/axjd489

In the insoluble fraction of the MSA cortex, differential expression analysis identified 651 upregulated and 625 downregulated proteins compared to controls, of which 308 and 322 proteins respectively passed multiple correction at FDR < 0.05 (**Fig. 1B**). Upregulated proteins included mitochondrial stress markers, such as voltage-dependent anion channel 2 (VDAC2), lipid transport proteins such as Apolipoprotein L2 (APOL2), and proteins involved in aggregate clearance such as the sequestosome 1 (SQSTM1/p62). Other key inflammatory mediators including optineurin (OPTN), myeloid-associated differentiation marker (MYADM), and signal transducer and activator of transcription 1 (STAT1), were also identified (**Fig. 1C**). The elevation of STAT1, a master transcriptional driver of inflammatory interferon signaling, indicates an early-stage, robust neuroinflammation in the frontal cortex prior to extensive inclusion accumulation (44, 45). Ingenuity Pathway Analysis (IPA) of the insoluble proteomics data further identified widespread immune activation across inflammation-modulating pathways in the insoluble cortical proteome, including IL-8 signaling, IL-1 signaling, virus entry via endocytic pathways, IL-3 signaling, IL-22 signaling, the STAT3 pathway, and IL-6 signaling; the 20 most significantly enriched pathways are shown (**Fig. 1D**). Many of the enriched interleukin pathways do share substantial gene overlap and are not independent, reflecting a common JAK/STAT and NF-κB signaling module.

Direct comparison of the MSA cerebellum against the cortex in the same patients demonstrated a pronounced regional elevation of neuroinflammation within the cerebellar insoluble proteome (**Fig. 1E**). Individual intensity box-and-whisker plots showed significant increases in the cerebellum for Janus Kinase 1 (JAK1), immunoglobulin heavy constant gamma chains (IGHG2 and IGHG3), and leukotriene A4 hydrolase (LTA4H), alongside signal transducers STAT3 and STAT5B (**Fig. 1F**) (46). Several of these mediators are context-dependent: STAT3 and STAT5B transduce both pro-inflammatory and immunoregulatory signals, and LTA4H has both pro-inflammatory and inflammation-resolving activities, indicating a mixed rather than uniformly pro-inflammatory cerebellar signature. Gene Ontology (GO) enrichment analysis of proteins elevated in the cerebellum relative to the cortex identified predominantly adaptive immune processes, including regulation of lymphocyte differentiation, T cell differentiation and activation, immunoglobulin diversification and production, and viral defense responses (**Fig. 1G**). This is consistent with sustained immune activation at this advanced pathological state.

Together, human tissue proteomics of the insoluble proteome reveals a regional difference in neuroinflammation: chronic adaptive immune activation in the cerebellum, the aggregate-saturated primary pathology site, relative to the cortex, accompanied by early initiation of innate inflammatory pathways in the frontal cortex, a region of secondary spatial involvement, relative to controls.

### Regional differences in α-synuclein inclusion burden and modification in MSA, with proteolysis restricted to the C-terminal tail

Postmortem proteomic profiling indicated heightened neuroinflammation in the insoluble proteome of the cerebellum relative to the cortex in MSA patients, consistent with pathological evidence of severe neurodegeneration and increased α-synuclein accumulation in cerebellar oligodendrocytes (2). To assess the regional pathological burden, immunohistochemical staining of fixed MSA brain tissues was performed. Inclusions in the heavily affected MSA cerebellum exhibited dense immunoreactivity for α-synuclein (LB509, aa 115-122), phosphorylated α-synuclein (pS129), and sequestosome 1 (p62), all of which are characteristic of advanced glial cytoplasmic inclusion (GCI) pathology. In contrast, cortical sections (BA9) displayed sparse inclusion staining, representative of an early or progressing regional disease stage (**Fig. 2A**).

**Figure 2.**
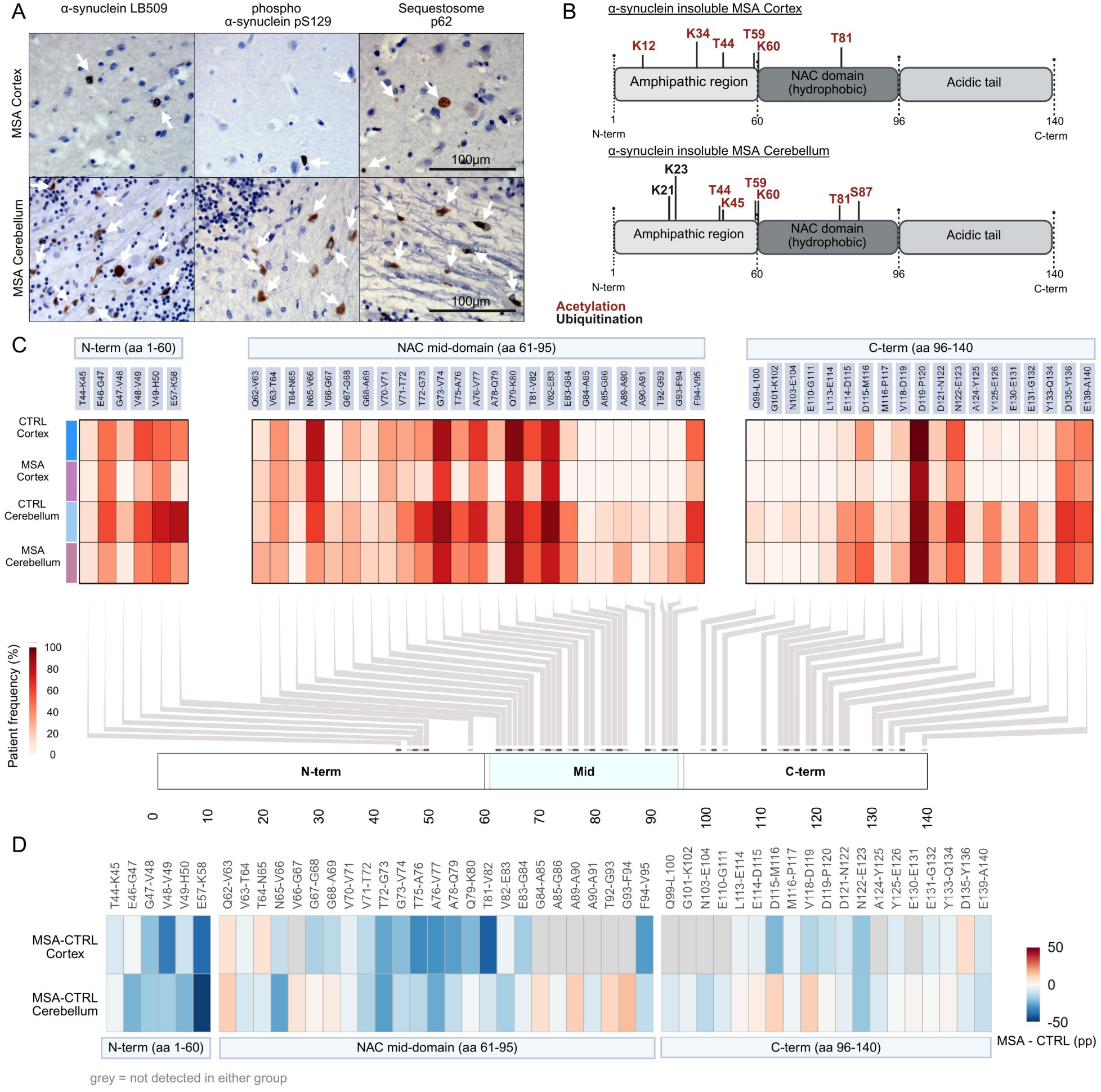
Regional α-synuclein inclusion density, modification, and proteolytic accessibility in MSA. (A) Representative immunohistochemical staining of postmortem MSA cortex (top; early/progressing pathology) and cerebellum (bottom; advanced GCI pathology) for α-synuclein (LB509, aa 115–122), phosphorylated α-synuclein (pS129), and sequestosome-1 (p62). White arrows indicate positive (brown) immunoreactivity in each panel. Immunoreactivity was marked denser in the cerebellum than the cortex for all three markers. Scale bars = 100 μm. Control tissue was not stained because glial cytoplasmic inclusions are absent in control brains by neuropathological definition. (B) PTM map of sarkosyl-insoluble α-synuclein isolated from MSA cortex (top) and cerebellum (bottom), showing acetylation (red) and ubiquitination (black) sites. Sites are shown where identified in at least 2 of 17 patients. Acetylation was detected at five N-terminal sites (K12, K34, T44, T59, K60) and at T81 in the cortex; the cerebellum shared T44, T59, K60 and T81 and showed additional acetylation at K45 and S87. Ubiquitination at K21 and K23 was detected only in the cerebellum. (C) Detection frequency of endogenous non-tryptic α-synuclein cleavage sites in sarkosyl-insoluble fractions from control (n = 28) and MSA (n = 17) frontal cortex and cerebellum. Each column is one cleavage site, each row one group, and color indicates the percentage of cases in that group in which the corresponding semi-tryptic peptide was identified. Sites are ordered by residue position along the α-synuclein sequence; the three blocks correspond to the stretches of sequence in which cleavage was detected and align with the N-terminal (residues 1–60), NAC (61–95) and C-terminal (96–140) domains. Cleavage frequencies were higher in the cerebellum than the cortex in both the control and MSA cohorts. (D) Difference in detection frequency between MSA and control within each region, in percentage points (MSA – CTRL). Cleavage was reduced in MSA across most of the sequence, and the reduction was smallest along the C-terminal tail. Blue indicates lower frequency in MSA, red higher frequency, white no change, and grey marks sites not detected. Created in BioRender. https://BioRender.com/axjd489

To determine whether the observed insoluble proteome alterations correlate with α-synuclein molecular remodeling, we examined the truncations and post-translational modifications (PTMs) of sarkosyl-insoluble α-synuclein in MSA (47). Given the known role of modifications in modulating α-synuclein aggregation, we mapped PTMs on insoluble α-synuclein from both regions using parallel FragPipe and MASCOT searches, reporting sites identified in at least two of 17 MSA patients (48). In the cortex, α-synuclein displayed acetylation at five N-terminal sites (K12, K34, T44, T59 and K60) and at T81 within the NAC domain. N-terminal lysine acetylation has been consistently reported in synucleinopathies (23, 49). The cerebellum shared acetylation at T44, T59, K60 and T81, and showed additional acetylation at K45 and at S87 within the NAC domain. K34 acetylation was detected only in the cortex. Furthermore, lysine ubiquitination was identified at K21 and K23 in the cerebellum and was absent from the cortex (**Fig. 2B**).

A semi-tryptic database search identified endogenous non-tryptic cleavage of α-synuclein in both MSA and CTRL (**Fig. 2C**). Protein cleavage products are identified across all normal tissues because of normal protein turnover, but cleavage site preference can change under stress conditions. Cleavage was quantified as the percentage of cases in which peptides with non-tryptic cleavage sites were detected and is reported per site for each group (**Fig. 2C**) and as the difference between MSA and control within each region (**Fig. 2D**). Cerebellar tissue showed higher cleavage frequencies than cortical tissue in both cohorts, indicating a regional rather than a disease-related difference in basal proteolysis. Across most of the sequence, however, cleavage was less frequent in MSA than in CTRL tissue, and this reduction was unevenly distributed: it was concentrated within the N-terminal (aa 1–60) and NAC (aa 61–95) domains and least pronounced along the C-terminal acidic tail (aa 96–140) (**Fig. 2D**). The C-terminal acidic tail of α-synuclein is intrinsically disordered and solvent-exposed, whereas the N-terminal and NAC regions become conformationally constrained within aggregated α-synuclein; cryo-electron microscopy of α-synuclein filaments from MSA brain accordingly places residues 14 to 94 within a tightly packed ordered core, with the ordered region extending to residue 99 in some protofilaments, while the C-terminal tail remains disordered (50). The regional pattern observed here is therefore consistent with reduced protease access to the N-terminal and NAC domains in MSA tissue, leaving the C-terminal tail as the most accessible region of insoluble α-synuclein (26, 51).

### Pro-inflammatory cytokines amplify aggregation in an MSA-seeded α-synuclein FRET biosensor assay

To determine whether pro-inflammatory signaling directly modulates seeding propensity of human MSA seeds within a controlled cellular environment, we employed an MSA-seeded α-synuclein Förster Resonance Energy Transfer (FRET) biosensor assay. Sarkosyl fractionation of cerebellar tissue from MSA patients (n=6) and age-matched controls (CTRL, n=6) was performed to isolate pooled sarkosyl-insoluble (pathological) and soluble brain fractions. These fractions were transfected into HEK293T biosensor cells using Lipofectamine, stably co-expressing two full-length wild-type human α-synuclein monomers, each fused at the C-terminus to either CFP or YFP. To model the chronic pro-inflammatory cytokine milieu identified in the MSA cerebellum, cells were treated 2 h post-transfection with recombinant IFN-γ and TNF-α (50 ng/ml each) or ddH_2_O, and aggregation was assessed at 72 h via fluorescence microscopy, immunostaining, and flow cytometry FRET (**Fig. 3A**).

**Figure 3.**
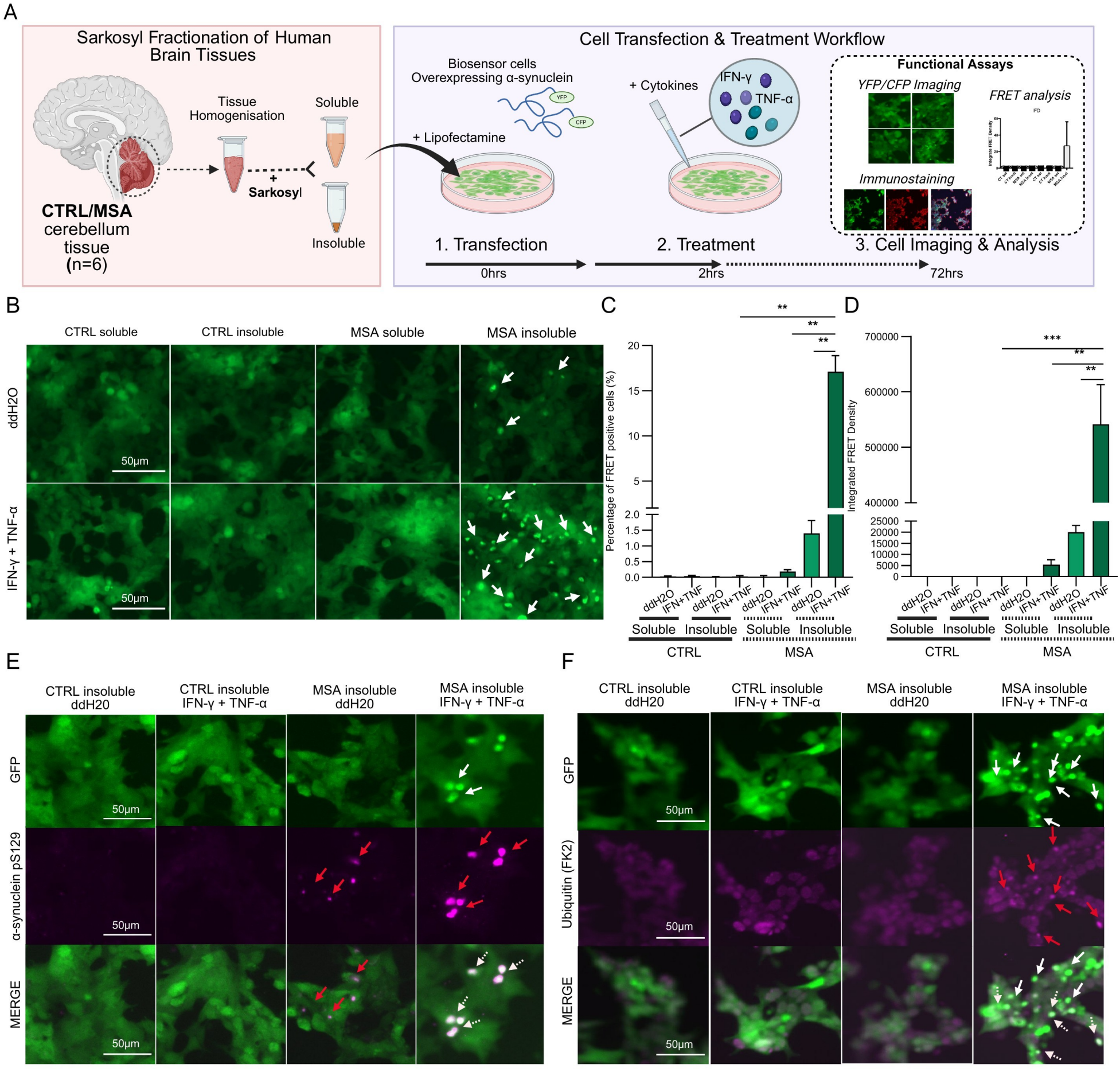
Pro-inflammatory cytokines amplify aggregation in an MSA-seeded α-synuclein FRET biosensor assay. (A) Schematic of the experimental workflow: Pooled sarkosyl-fractionated MSA (n=6) and CTRL (n=6) cerebellar tissue were transfected into HEK293T biosensor cells stably co-expressing separate α-synuclein-CFP and α-synuclein-YFP monomers. Two hours post-transfection, cells were treated with pro-inflammatory cytokines (IFN-γ and TNF-α, 50 ng/mL each) or ddH_2_O and analyzed at 72h by fluorescence imaging, immunostaining and flow cytometry FRET assays. (B) Representative images of sarkosyl soluble and insoluble CTRL and MSA tissue transfected into the biosensor cells. Cells transfected with MSA insoluble tissue treated with ddH_2_O displayed baseline CFP/YFP-positive α-synuclein puncta (green, white arrows) which were markedly increased by cytokine treatment (IFN-γ + TNF-α, 50 ng/ml). (C) Bar plots showing the percentage of FRET-positive cells. MSA insoluble seeds with IFN-γ + TNF-α treatment resulted in 17.1 ± 1.8% FRET-positive cells, compared to 1.4 ± 0.4% in MSA insoluble seeds with ddH₂O, and below 0.2% across all CTRL and soluble conditions. (D) Bar plots of Integrated FRET Density (IFD). IFD analysis demonstrated a significant increase in MSA insoluble seeds with IFN-γ + TNF-α (IFD approx. 550,000) compared to CTRL insoluble with IFN-γ + TNF-α (IFD approx. 55; 10,000-fold increase, p = 0.0023), MSA soluble with IFN-γ + TNF-α (IFD approx. 5,500; 100-fold increase, p = 0.0023), and MSA insoluble with ddH₂O (IFD approx. 20,000; 27-fold increase, p = 2.9 × 10⁻⁵). All bar graphs represent mean ± SD of three biological replicates. Significance was assessed by two-way ANOVA on Log10-transformed values, with Holm-corrected Welch t-tests for selected pairwise comparisons (**p < 0.01, ***p < 0.001). (E) Immunostaining for phosphorylated pathological α-synuclein (pS129) (magenta). MSA insoluble-transfected cells displayed small pS129-positive puncta (red arrows) under ddH_2_O, whereas cytokine-treated cells displayed large pS129-positive inclusions co-localizing with CFP/YFP puncta (white arrows). (F) Pan-ubiquitin (FK2 antibody) immunostaining (magenta). Cytokine treatment increased overall ubiquitin reactivity, with CFP/YFP-positive α-synuclein aggregates co-localizing with FK2 ubiquitin staining in a subset of inclusions (white arrows; non-overlapping puncta indicated by red arrows). Scale bars = 50µm in (B), (E) and (F). In (E) and (F), GFP denotes the green fluorescence channel used to image the α-synuclein-CFP/YFP biosensor. Created in BioRender. https://BioRender.com/axjd489

Biosensor cells transfected with insoluble MSA seeds displayed baseline formation of CFP/YFP-positive α-synuclein puncta under control conditions (ddH_2_O), confirming the intrinsic templating competence of human-derived MSA seeds (10). Remarkably, the addition of pro-inflammatory cytokines selectively amplified aggregate formation in cells seeded with insoluble MSA fractions, whereas cells transfected with CTRL fractions or MSA soluble fractions exhibited negligible aggregation (**Fig. 3B**). Thus, while monomeric α-synuclein overexpression or cytokine exposure alone is insufficient to drive spontaneous aggregation, pro-inflammatory cytokine signaling substantially exacerbates aggregate accumulation once seeded by pathological MSA templates. Furthermore, this increased aggregation was observed only after 72 hours of cytokine treatment, indicating that inflammatory signaling increases the overall extent of aggregate accumulation rather than merely accelerating initial kinetics (**Supplementary Fig. 1A).**

Quantitative flow cytometry FRET showed a marked increase in α-synuclein aggregation under inflammatory conditions. Briefly, FRET analysis measures the proximity and interaction between an α-synuclein-CFP donor and α-synuclein-YFP acceptor fluorophores within a specific nanoscale distance range (<10nm), providing a direct readout of co-aggregation across 10,000 single cells per well (52). Analysis of FRET-positive cells revealed that 17.1 ± 1.8% of biosensor cells exhibited positive intermolecular FRET when treated with insoluble MSA seeds and cytokines, a 12.3-fold increase over the 1.4 ± 0.4% observed in ddH₂O-treated MSA insoluble seeded cells, while all CTRL and soluble conditions remained below 0.2% (**Fig. 3C**). Two-way ANOVA on log-transformed values confirmed a significant seed × cytokine interaction (F (3,16) = 5.98, p = 0.0062), with no significant main effect of cytokine treatment alone (F (1,16) = 0.89, p = 0.361). Quantification of Integrated FRET Density (IFD), which captures both seeding frequency and aggregate fluorescence intensity, confirmed a significant upregulation of overall aggregate burden in biosensors treated with insoluble MSA fractions both with and without cytokine exposure (**Fig. 3D**). Specifically, comparing cytokine-treated biosensors exposed to MSA insoluble seeds versus MSA soluble fractions demonstrated a 100-fold (9,900%) increase in IFD, while adding cytokines to insoluble MSA seeds produced a 27-fold increase relative to insoluble seeds alone in ddH2O (**Fig. 3D**). Two-way ANOVA on log-transformed IFD values revealed a significant seed × cytokine interaction (F (3,14) = 27.07, p = 4.4 × 10⁻⁶), confirming that cytokine stimulation amplified aggregation only in cells exposed to MSA-derived material. Cytokine treatment alone had no significant main effect (F (1,14) = 2.69, p = 0.123), consistent with inflammatory signaling being insufficient to initiate aggregation in the absence of seeding. Cytokine treatment did not increase aggregation in any control condition (CTRL soluble, CTRL insoluble; Fig. 3C, D), despite identical exposure of the biosensor construct to inflammatory stimulation across all groups.

To verify whether C-terminally tagged biosensor aggregates retain key structural and biochemical hallmarks of human MSA inclusions, we assessed PTMs and epitope accessibility by immunostaining (**Fig. 3E, F**). Cells were stained with the same pS129 antibody used for human tissue immunohistochemistry and a pan-ubiquitin (FK2) antibody (**Fig. 2A**). ddH2O-treated MSA-seeded cells displayed small pS129-positive puncta with limited co-localization with CFP/YFP puncta. In contrast, cytokine treatment induced large, condensed pS129-positive inclusions that overlapped extensively with CFP/YFP puncta, recapitulating the hyperphosphorylated phenotype of cerebellar GCIs (**Fig. 3E**). While cytokine stimulation broadly elevated diffuse ubiquitin immunoreactivity across conditions, condensed co-localization of pan-ubiquitin (FK2) with CFP/YFP-positive aggregates occurred exclusively in cells exposed to both MSA insoluble seeds and cytokines, although not all CFP/YFP puncta overlapped with FK2 ubiquitination (**Fig. 3F**). Furthermore, immunostaining with the Syn1 antibody (aa 91-99) revealed minimal overlap with CFP/YFP-positive aggregates, with Syn1 remaining predominantly distributed within the diffuse cytosolic pool and along the cell periphery (**Supplementary Fig. 1B**). The Syn1 epitope lies at the C-terminal boundary of the ordered filament core, and its restriction to the diffuse pool in these cells indicates that the epitope is poorly accessible within biosensor inclusions, consistent with the accessibility boundary identified by mass spectrometry in human MSA tissue (**Fig. 2C, D**).

### Inflammation and pathological seeds synergistically reshape the cellular proteome, amplify α-synuclein ubiquitination, and redirect cleavage towards the C-terminus

To examine the cellular response to 1) pathological α-synuclein, 2) an activated inflammatory environment, and 3) the combined effects of both, within the MSA-seeded α-synuclein FRET biosensor assay, we applied global proteomics. To capture both soluble and aggregated species, we employed an enrichment strategy combining simple cell lysis with sarkosyl fractionation, followed by mass spectrometry analysis (**detailed workflow in Supplementary Fig. 2**). Data from both soluble and insoluble fractions were integrated to generate a global cellular proteome profile.

Cytokine exposure alone (*‘NoSeeds + cytokines’*) upregulated canonical inflammatory mediators including STAT1, LGALS3BP (Lectin Galactoside-binding Soluble 3 Binding Protein), IFIT1, and NF-κB2, alongside antigen-presentation machinery (HLA-A, HLA-B, B2MG, PSME1, PSME2) and human MSA-associated proteins APOL2 and OPTN (**Fig. 4A**). Gene Ontology (GO) biological pathway analysis revealed top pathways involved in response to virus and antigen presentation (**Supplementary Fig. 3A**). Transfection of insoluble MSA seeds alone *(‘MSA insoluble + H_2_O’*) induced a distinct proteome enriched for mitochondrial regulators also identified in MSA (VDAC1, VDAC2), oxidative stress markers (GPX1), and lysosomal protease cathepsin C (CTSC) (**Fig. 4B**). Most of the pathways upregulated with MSA-insoluble seed transfection involved mitochondrial function (**Supplementary Fig. 3B**). Mitochondrial dysfunction is a consistently reported pathway in PD and more recently MSA (53). Strikingly, combining MSA seeds with cytokines (‘*MSA insoluble + cytokines’*) produced a convergent proteomic signature. Similar to cytokine treatment alone, the combined condition exhibited robust upregulation of proteins involved in inflammatory signaling, antigen processing, and immunoproteasome regulation, alongside multiple proteins enriched in human MSA brain tissue. Notably, the autophagy adaptors SQSTM1 and OPTN were significantly elevated, consistent with their elevation in the MSA cortex (**Fig. 1B**, **Fig. 4C**). Overall, this combined condition was characterized by induction of canonical inflammatory mediators, MSA-associated proteins (including SQSTM1, APOL2, and OPTN), and regulators of oxidative stress such as GPX4 (**Fig. 4C**). GO term enrichment revealed upregulation of defense response to virus and antigen processing and presentation, alongside endoplasmic reticulum and phagocytic vesicle membrane components, protein-folding chaperone binding, and-consistent with the elevation of GPX4-glutathione peroxidase activity (**Supplementary Fig. 3C**). Venn diagram comparison with the human MSA cortical proteome revealed that combined exposure to seeds and cytokines yielded the highest proteomic overlap (17 shared proteins) relative to cytokines alone (6 proteins) or seeds alone (11 proteins) (**Fig. 4D**).

**Figure 4.**
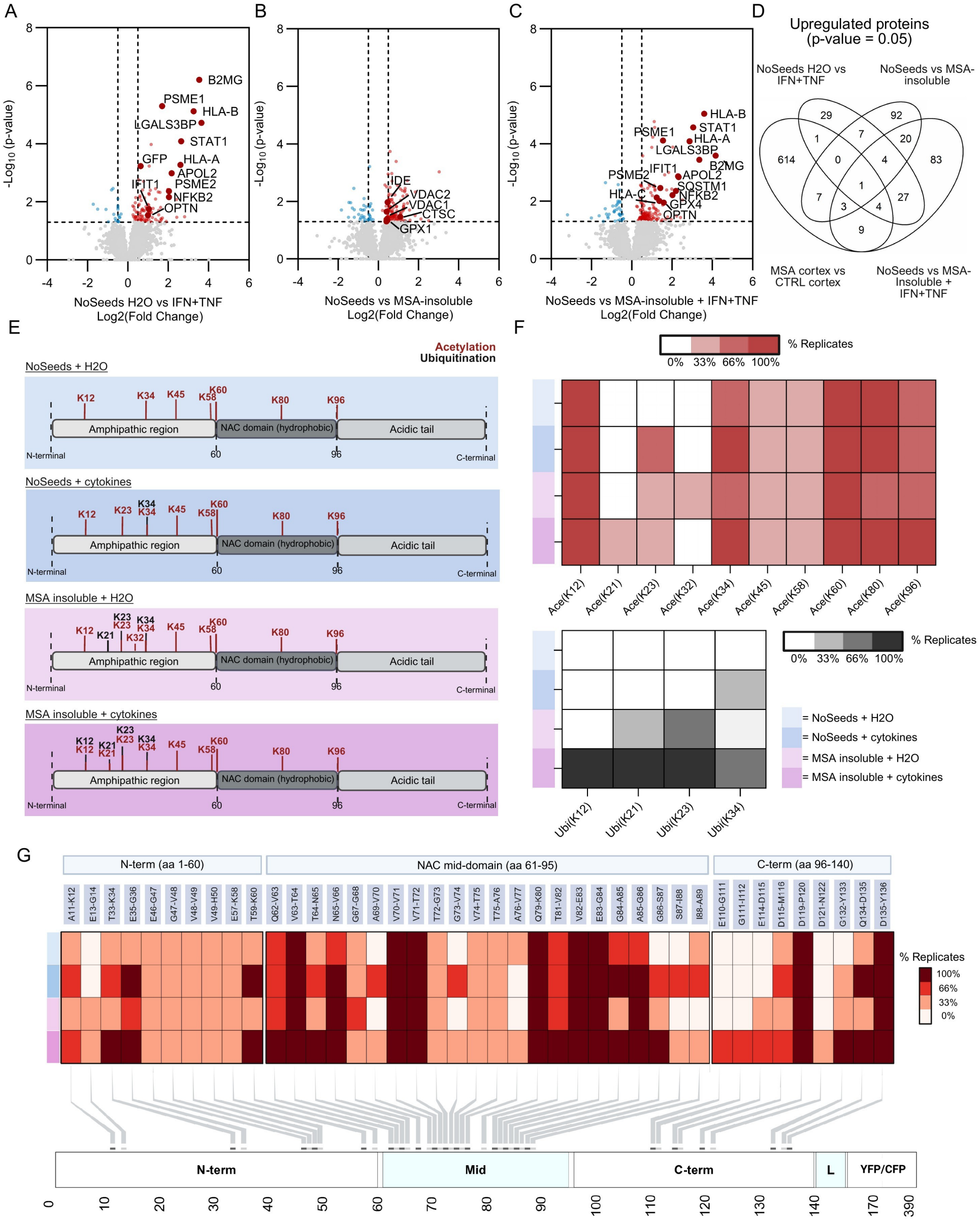
Proteomic changes of the cellular proteome and α-synuclein are induced by inflammation. (A-C) Volcano plots showing differentially abundant proteins (unadjusted p < 0.05) relative to unstimulated control (NoSeeds + H_2_O) following (A) pro-inflammatory cytokine treatment alone (NoSeeds + cytokines), (B) transfection of pooled sarkosyl-insoluble MSA cerebellar seeds alone (MSA insoluble + H_2_O), and (C) combined MSA insoluble seed transfection and cytokine treatment (MSA insoluble + cytokines). Cytokine treatment alone induced inflammatory and antigen-presentation proteins (STAT1, LGALS3BP, IFIT1, NF-κB2, HLA-A, HLA-B, B2MG, PSME1, PSME2); seeds alone induced mitochondrial and lysosomal proteins (VDAC1, VDAC2, GPX1, CTSC); the combined condition induced both, together with the autophagy adaptors SQSTM1 and OPTN and the oxidative stress regulator GPX4. Dashed lines indicate an unadjusted -Log_10_ p-value of 1.3 (p < 0.05) and Log_2_ fold changes of < -0.5 and > 0.5. Differential abundance was assessed by two-tailed unpaired Student t-tests comparing three biological replicates per condition against three unstimulated control replicates (NoSeeds + H₂O); -Log₁₀ p-values are plotted on the y-axis. GFP denotes peptides shared by the CFP and YFP moieties of the α-synuclein biosensor construct. (D) Venn diagram illustrating the overlap of significantly upregulated proteins (unadjusted p < 0.05) across the biosensor conditions with the post-mortem human MSA cortical insoluble proteome (MSA cortex vs CTRL cortex), demonstrating maximal overlap in the combined seed and cytokine condition (17 shared proteins, compared to 6 with cytokines alone and 11 with MSA seeds alone). (E) Schematic map of cumulative α-synuclein PTMs identified across the four experimental groups, depicting site-specific lysine acetylation (red) and ubiquitination (black). Acetylation was present across all four conditions, whereas ubiquitination was detected only in cytokine-treated or seeded cells. (F) Heatmaps depicting detection frequencies (% of three biological replicates) of site-specific acetylation (top) and ubiquitination (bottom) across experimental groups, highlighting the condition-dependent amplification of multi-site ubiquitination (K12, K21, K23, and K34) in cells exposed to both MSA seeds and cytokines. Ubiquitination was absent without seeds or cytokines, restricted to K34 (33% of replicates) with cytokines alone, present at K21 and K23 (67%) with seeds alone, and detected in all replicates at K12, K21 and K23 with seeds and cytokines combined. (G) Heatmap of non-tryptic α-synuclein cleavage frequencies (% of three biological replicates) across the four experimental groups, with sites ordered by residue position and grouped by the N-terminal (aa 1–60), NAC (aa 61–95) and C-terminal (aa 96–140) domains of α-synuclein. In seeded cells, cytokine treatment increased cleavage preferentially at C-terminal sites, including E110-G111, G111-I112, E114-D115, D115-M116, G132-Y133 and Q134-D135. The lower schematic maps individual cleavage sites onto the primary α-synuclein biosensor sequence, indicating the N-terminal domain, mid-domain/NAC region, C-terminal domain, linker (L), and C-terminal fluorophore tag (CFP/YFP). Created in BioRender. https://BioRender.com/axjd489

We next characterized molecular alterations of α-synuclein, including PTMs and proteolytic cleavage, by analyzing insoluble fractions while integrating complementary information from soluble fractions. For this we examined four conditions: *‘NoSeeds + H₂O’*, *‘NoSeeds + cytokines’*, *‘MSA insoluble + H₂O’*, and *‘MSA insoluble + cytokines’*. This design enabled us to distinguish α-synuclein changes induced by inflammation alone from those occurring during seeded aggregation under inflammatory conditions.

We first mapped all identified PTMs on α-synuclein across the four experimental conditions (**Fig. 4E, F**). Across all groups, α-synuclein displayed a consistent baseline acetylation profile spanning several N-terminal and mid-domain lysine residues, though cytokine exposure increased acetylation frequency at specific sites, most notably K23 and K34 (**Fig. 4E, F**). In contrast, ubiquitination exhibited strict condition-dependency. It was absent in non-seeded control cells (*‘NoSeeds + H_2_O’*), whereas cytokine treatment alone (*‘NoSeeds + cytokines’*) induced low-frequency ubiquitination restricted to K34 (33% of replicates), whereas transfection of pathological MSA seeds (*‘MSA insoluble + H_2_O’*) established consistent ubiquitination at K21 and K23 (67% of replicates) (**Fig. 4E, F**). Combining MSA seeds with pro-inflammatory cytokines (*‘MSA insoluble + cytokines’*) further amplified this modification, driving 100% replicate detection across K12, K21 and K23 alongside 67% replicate detection at K34 (**Fig. 4E, F**). These findings indicate that while human MSA α-synuclein seeds introduce or template baseline ubiquitination at K21 and K23, an inflammatory environment actively promotes broader multi-site ubiquitination, including novel modification at K12, providing a molecular basis for enhanced aggregation observed under inflammatory conditions. Notably, K21 and K23 are the same two residues at which ubiquitination was detected in insoluble α-synuclein from human MSA cerebellum (**Fig. 2B**), indicating that MSA seeds template a site-specific ubiquitination signature rather than generalized modification.

Given the upregulation of immunoproteasome and lysosomal pathways, we mapped endogenous non-tryptic α-synuclein cleavage across the four cellular conditions (**Fig. 4G**). Cytokine exposure increased cleavage overall, but the distribution of that increase depended on the presence of MSA seeds. In the absence of seeds (’NoSeeds + cytokines’ versus ’NoSeeds + H₂O’), cytokines raised cleavage to a similar extent across the N-terminal, NAC and C-terminal domains. In seeded cells (’MSA insoluble + cytokines’ versus ’MSA insoluble + H₂O’), the increase was concentrated at the C-terminus, while the N-terminal and mid-domain responses were indistinguishable from those in non-seeded cells. This seed-dependent redirection of proteolysis towards the C-terminal tail (p = 0.0086) parallels the seed × cytokine interaction in aggregation burden (**Fig. 3D**).

Individual sites followed the same pattern. Relative to ’MSA insoluble + H₂O’, cells treated with ’MSA insoluble + cytokines’ showed cleavage at E110-G111 and G111-I112 rising from undetectable to 67% of replicates, at E114-D115 and D115-M116 from 33% to 67%, and at G132-Y133 and Q134-D135 from 33% to 100% (**Fig. 4G**). Cleavage at E114-D115 corresponds to the truncation generating the 1–114 α-synuclein, which exhibits accelerated seeding and aggregation kinetics *in vitro* and labels pathological inclusions in both MSA and Lewy body disorder (LBD) patient brains (54).

Collectively, these data indicate that inflammatory stress increases α-synuclein cleavage along the C-terminal tail, the same region that remains accessible on insoluble α-synuclein in human MSA tissue (**Fig. 2C, D**). Because removal of the inhibitory acidic tail promotes fibrillization, this redistribution offers a structural basis for the 27-fold seeding amplification observed in our biosensor assay and links inflammatory signaling to the molecular alterations found in human MSA pathology (55, 56).

### Systemic inflammation drives region-specific proteomic remodeling and α-synuclein alterations in MBP-hαSyn MSA mice

To investigate the impact of acute inflammation on α-synuclein aggregation *in vivo*, we utilized the MBP-hαSyn MSA mouse model, which overexpresses human α-synuclein in oligodendrocytes under the myelin-basic protein (MBP) promoter. Six-month-old MBP-hαSyn MSA mice were challenged daily via intraperitoneal (i.p.) injection with PBS (n=7, mixed sexes) or Escherichia coli O55:B5 lipopolysaccharide (LPS) (n=9, mixed sexes) for 7 consecutive days – an established repeated peripheral endotoxin regimen shown to induce CNS (central nervous system) neuroinflammation and α-synuclein accumulation across nigral and extranigral regions (57–60) (**Fig. 5A**). Mirroring our human regional experiment along a spatial pseudotime axis of disease progression, 6-month-old MBP-hαSyn mice exhibit extensive, advanced baseline cerebellar aggregate burden alongside early, emerging pathology in cortical regions (40). Consistent with systemic inflammatory challenge, LPS-treated mice exhibited transient sickness behavior, including a 10–20% reduction in body weight by Day 7 (**Supplementary Fig. 4**). After the treatment period on Day 8, brains were collected; hemibrains were fixed for immunostaining, and the cerebellum and cortex were micro-dissected and frozen for mass spectrometry analysis (**Fig. 5A**).

**Figure 5.**
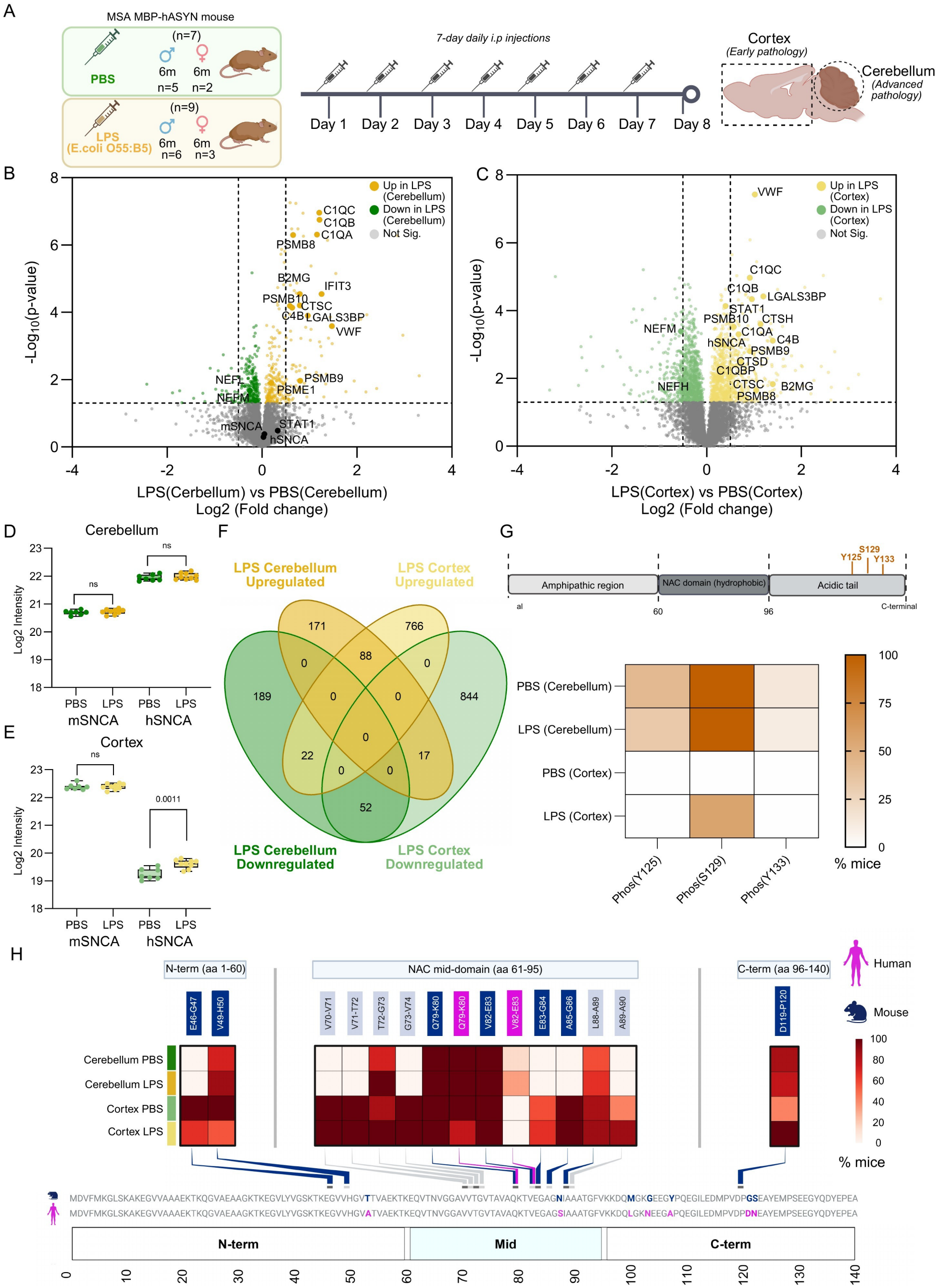
Systemic LPS-induced inflammation alters brain proteome and α-synuclein in MBP-hαSyn MSA mice. (A) Experimental design. Six-month-old MBP-hαSyn MSA mice were injected intraperitoneally (i.p.) with PBS (n=7, 5 male, 2 female) or LPS E. coli O55:B5 (n=9, 6 male, 3 female) daily for 7 days. Brains were collected on Day 8; half-brains were fixed for immunostaining, and the cerebellum and cortex were micro-dissected for mass spectrometry. (B-C) Volcano plots showing proteomic remodeling in response to LPS treatment in the cerebellum (B) and cortex (C) compared to PBS-treated mice. In the cerebellum, 280 proteins were upregulated and 265 downregulated (46 upregulated passing FDR < 0.05); in the cortex, 894 were upregulated and 917 downregulated (160 and 87 respectively passing FDR < 0.05). LPS induced complement proteins, immunoproteasome subunits, CTSC, and VWF in both regions, with maximal elevations of VWF, and cathepsins C/D in the cortex, where STAT1 was also elevated, alongside neurofilament downregulation (NEFL/NEFM/NEFH). Dashed lines indicate an unadjusted -Log_10_ p-value of 1.3 (p < 0.05) and Log_2_ fold changes of < -0.5 and > 0.5. (D-E) Total endogenous mouse (mSNCA) and transgenic human (hSNCA) α-synuclein Log_2_ intensities in the cerebellum (D) and cortex (E). Box-and-whisker plots display individual data points with min–to-max whiskers. Neither species changed in the cerebellum, whereas human α-synuclein was significantly increased in the LPS-treated cortex without a change in mouse α-synuclein. Statistical significance was calculated using two-tailed t-tests, with p-values indicated or ns if not significant. (F) Venn diagram displaying the regional proteomic overlap between cortex and cerebellum. Venn diagrams were constructed from unique gene symbols after collapsing isoforms and duplicate protein groups, so totals differ slightly from the protein-group counts in (B) and (C). (G) Schematic and heatmap depicting the detection frequency (% mice) of α-synuclein C-terminal phosphorylation sites (Y125, S129, Y133) in the cerebellum and cortex of PBS- and LPS-treated mice. Cortical pS129 was detected in 0 of 7 PBS-treated and 5 of 9 LPS-treated mice (Fisher’s exact test, p = 0.034). (H) Heatmap of non-tryptic α-synuclein cleavage frequencies (% mice; PBS n=7, LPS n=9) in TBS-soluble fractions from the cerebellum and cortex of PBS- and LPS-treated mice. Sites are ordered by residue position and grouped by the N-terminal (aa 1-60), NAC (aa 61-95), and C-terminal (aa 96-140) domains of α-synuclein. Because MBP-hαSyn mice carry both human and endogenous mouse α-synuclein, peptides spanning positions at which the two sequences differ were assigned by species. Header boxes and alignment lines indicate mouse-specific (dark navy), human-specific (magenta), and shared mouse/human (grey) sequence regions along the primary α-synuclein sequence. In the cortex, LPS reduced detection at the two N-terminal sites and increased detection towards the C-terminus, most markedly at D119-P120 (3 of 7 PBS versus 9 of 9 LPS mice). Created in BioRender. https://BioRender.com/axjd489

Global proteomic profiling of the TBS-soluble fractions demonstrated that peripheral LPS administration triggered robust inflammatory changes in both the cerebellum and the cortex (**Fig. 5B, C**). In the cerebellum, 280 proteins were upregulated and 265 downregulated, of which 46 upregulated and no downregulated proteins passed multiple correction testing at FDR < 0.05. Systemic inflammation upregulated inflammatory mediators- including classical complement proteins (C1QC, C1QB, C1QA, and C4B), IFIT3, LGALS3BP, and MHC class I component B2MG. Proteasomal proteins also shifted, with increases in subunits PSME1, and PSMB8/9/10 indicating immunoproteasome activation (**Fig. 5B**). We also identified cathepsin C (CTSC) and von Willebrand factor (VWF), an established marker of blood-brain-barrier (BBB) disruption and neuroinflammation (61–63). Cerebellar STAT1 levels remained unchanged. Conversely, neurofilament light and medium chains (NEFL, NEFM) were significantly downregulated in LPS-treated mice, reflecting structural axonal damage (64, 65) (**Fig. 5B**). Quantification of mouse and human α-synuclein intensities revealed no significant differences between PBS- and LPS-treated mice in the cerebellum (**Fig. 5D**). This likely reflects the already advanced cerebellar aggregation at this age and the high baseline overexpression of human α-synuclein driven by the MBP promoter in cerebellar oligodendrocytes.

In contrast, systemic LPS-induced inflammation significantly remodeled the cortical proteome and increased human α-synuclein intensity (p = 0.0011) without affecting endogenous mouse α-synuclein (**Fig. 5C, E**). In the cortex, 894 proteins were upregulated and 917 downregulated, with 160 and 87 of these, respectively, passing FDR < 0.05. As transgene expression is driven by the MBP promoter, which was itself upregulated in the LPS-treated cortex, this increase may reflect both accumulation and elevated transgene expression. This cortical increase of human α-synuclein was accompanied by a pronounced inflammatory response, with VWF exhibiting the highest fold upregulation in the cortex (**Fig. 5C**). Other upregulated proteins included cathepsins C, D and H (CTSC, CTSD, CTSH), complement factors, immunoproteasome subunits, and STAT1, whereas structural neurofilament markers NEFM and NEFH were significantly downregulated (**Fig. 5C**). Overall, systemic inflammation exerted a far greater impact on the cortical proteome than on the cerebellar proteome, with 5.4-fold more FDR-significant changes in cortex (247 versus 46), and 88 commonly upregulated and 52 commonly downregulated proteins shared between regions (**Fig. 5F**). Pathways upregulated in the brains of the LPS treated mice included RNA splicing, GTP binding and metabolic processes (**Supplementary Fig. 5**). Together, these data demonstrate that systemic inflammation selectively accelerates cortical proteomic remodeling and human α-synuclein accumulation in MSA mice.

We next characterized the molecular profile of both mouse and human α-synuclein across regions and treatments (**Fig. 5G, H**). PTM analysis revealed no detectable acetylated or ubiquitinated peptides in either species within this mouse model. Several C-terminal phosphorylation sites were identified, including Y125, S129, and Y133, as summarized in the cumulative map (**Fig. 5G**). Phosphorylation at Y125 and Y133 was detected exclusively in the cerebellum at low-to-moderate frequency in both PBS- and LPS-treated mice. In contrast, S129 phosphorylation (pS129), a hallmark of pathological α-synuclein, was consistently detected in 100% of cerebellar samples regardless of treatment, underscoring the saturated baseline pathology in the 6-month cerebellum (28). Crucially, pS129 was completely absent (0%) in the cortex of MSA mice treated with PBS but emerged in 5 of 9 mice treated with LPS (Fisher’s exact test, p = 0.034; **Fig. 5G**).

To examine α-synuclein processing *in vivo*, we mapped non-tryptic cleavage sites in the cortex and cerebellum of PBS- and LPS-treated mice (**Fig. 5H**). Mouse analyses were performed on TBS-soluble fractions, as α-synuclein was not enriched in the insoluble fraction at this age. Because MBP-hαSyn mice express human α-synuclein against a background of endogenous mouse α-synuclein, peptides spanning positions at which the two sequences differ were assigned by species; the remainder are common to both. Cleavage was detected at more sites in the cortex than in the cerebellum, the opposite of the regional pattern in postmortem human MSA tissue (**Fig. 2C**).

Systemic LPS did not increase overall cleavage frequency in either region but redistributed it along the sequence within the cortex. Across the cortex, the change in N-terminal sites differed from that across the remainder of the sequence by 47.9 percentage points (exact permutation test, p = 0.022), indicating a shift in the distribution of cleavage rather than a change in any single site. Detection fell at both N-terminal sites (E46-G47 and V49-H50) and increased towards the C-terminus, most markedly at D119-P120, detected in only 3 of 7 PBS mice and in all 9 LPS-treated mice (Fisher’s exact test, p= 0.019). This cortical shift away from the N-terminus and towards the C-terminal boundary mirrors the shift observed in MSA-seeded biosensor cells (**Fig. 4G**).

Together, these findings show that systemic inflammation exacerbates cortical pathology in MBP-hαSyn MSA mice, driving cortical proteomic remodeling, de novo α-synuclein phosphorylation at S129, and site-specific redistribution of α-synuclein cleavage. Along this regional pseudotime gradient, while the mouse cerebellum exhibits minimal additional proteomic shifts due to its already saturated aggregation state at 6 months, the cortex remains highly susceptible to inflammatory stress.

### Imaging reveals region-specific cortical α-synuclein accumulation driven by systemic inflammation in MSA mice

To spatially map the α-synuclein pathology *in vivo* following systemic PBS or LPS challenge, we performed whole-slide sagittal brain imaging and high-resolution confocal microscopy on the 6-month-old MBP-hαSyn MSA mouse cohort (**Fig. 6A-C**). Spatial distribution was evaluated using Syn1 (α-synuclein, aa 91-99) and pS129 (phospho-α-synuclein associated with pathology).

**Figure 6.**
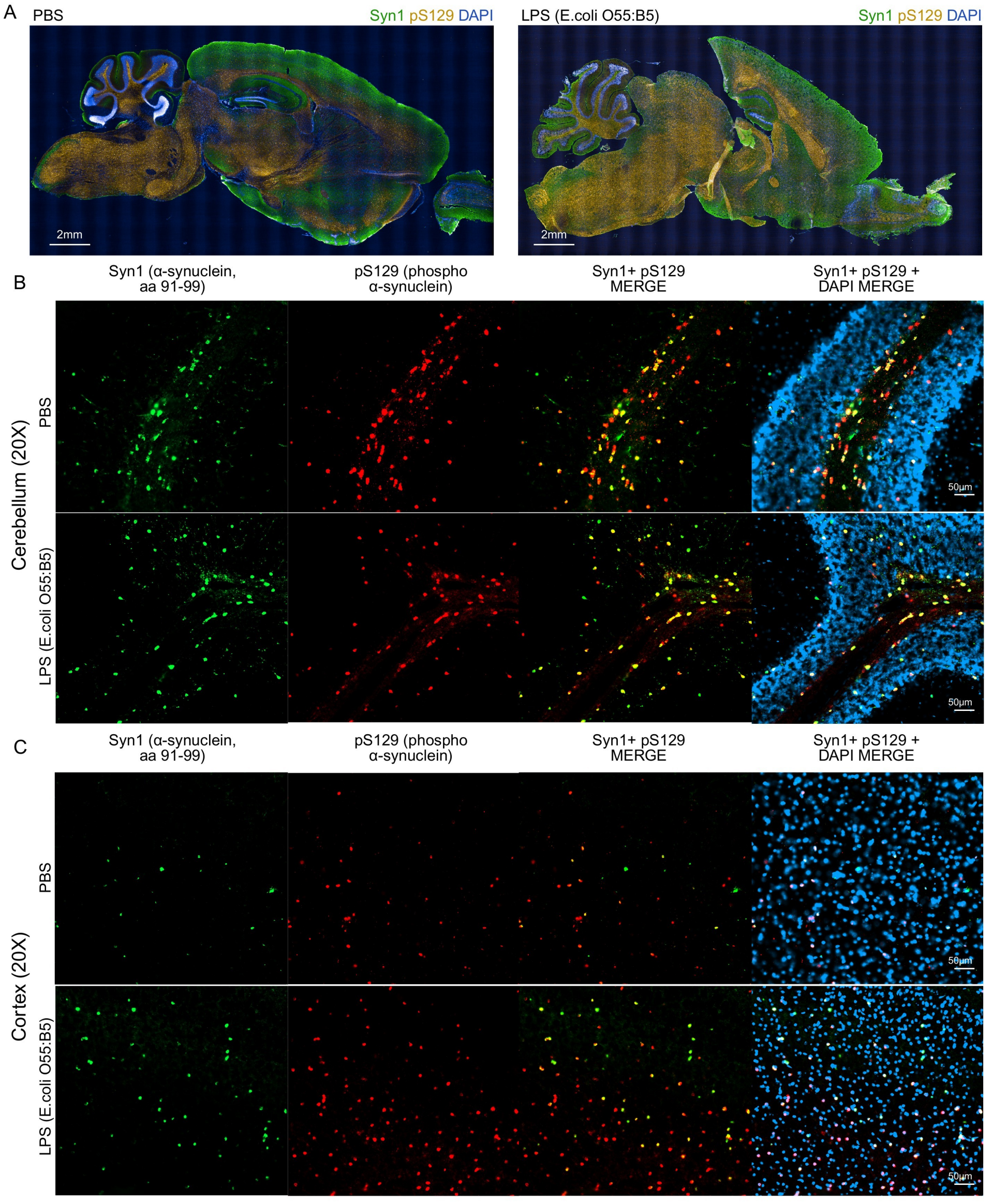
Immunostaining reveals brain region-specific effects of systemic inflammation on α-synuclein pathology in MSA mice. (A) Whole-slide imaging of sagittal brain sections immunostained for α-synuclein (Syn1, green), phosphorylated α-synuclein (pS129, yellow), and DAPI (blue) in PBS- and LPS-treated MBP-hαSyn mice. Cerebellar staining was abundant in both groups, while LPS-treated mice showed stronger cortical and subcortical labeling compared to PBS-treated mice. (B) Higher-magnification images (20X) of cerebellum immunostained for Syn1 (green) and pS129 (red) with DAPI (blue). Both groups showed abundant overlapping staining, with no major differences apparent. (C) Higher-magnification images (20X) of cortex immunostained for Syn1 (green) and pS129 (red) with DAPI (blue). In PBS-treated mice, Syn1 was sparse and pS129 appeared as scattered puncta, whereas LPS-treated mice showed more extensive Syn1 and pS129 labeling with partial overlap. Scale bars = 2mm (A) and 50µm (B, C). Created in BioRender. https://BioRender.com/axjd489

Sagittal section profiling corroborated the region-specific vulnerability along the spatial pseudotime axis observed in our proteomic data. In both PBS- and LPS-treated mice, Syn1 and pS129 immunoreactivity was prominently enriched along cerebellar white matter tracts, consistent with an established baseline aggregate load at 6 months (**Fig. 6A**). In contrast, systemic LPS challenge promoted widespread enrichment of Syn1 and pS129 signal across forebrain regions, extending from the midbrain into the basal ganglia and across multiple cortical layers (**Fig. 6A**, **Supplementary Fig. 6A**).

High-magnification confocal imaging of cerebellar tissue revealed comparable pathological architecture between treatment groups. In both PBS- and LPS-treated groups, Syn1 signal localized along cerebellar white matter tracts and extended into granular and molecular layers, with dense pS129 puncta frequently overlapping with Syn1 (**Fig. 6B**). This is consistent with systemic LPS challenge not further altering the already advanced, saturated pathology in the cerebellum. Conversely, high-magnification imaging of the cortex revealed stark, treatment-dependent pathological remodeling (**Fig. 6C**, **Supplementary Fig. 6B**). PBS-treated mice displayed sparse Syn1 and pS129 puncta with minimal overlap, whereas LPS-treated mice exhibited more extensive Syn1 and pS129 staining, with widespread pS129-positive puncta and partial overlap between the two channels (**Fig. 6C**, **Supplementary Fig. 6B**). Additional whole-slide and higher-magnification imaging across two further mice per group (n=3 per group) reinforced these observations (**Supplementary Fig. 6A, B**).

Together, these spatial imaging observations align with our proteomic findings, demonstrating that while established cerebellar pathology remains unchanged, systemic LPS challenge selectively increases cortical α-synuclein phosphorylation and promotes the anatomical expansion of pathology into forebrain regions.

## Discussion

MSA represents the most aggressive synucleinopathy, characterized by rapid clinical progression and highly pathogenic α-synuclein strains with potent seeding capacity (10). Although neuroinflammation is a recognized hallmark of MSA, its direct role in remodeling the insoluble proteome and modulating α-synuclein structure, cleavage, and aggregation has remained poorly defined at the molecular level (30). Here, by integrating postmortem human tissue proteomics with an α-synuclein-CFP/YFP FRET biosensor cellular assay and an *in vivo* MSA mouse model, we demonstrate that inflammatory stress is an active driver of proteomic and α-synuclein molecular remodeling, contributing to the anatomical expansion of pathology.

Proteomic analyses of the sarkosyl-insoluble fraction from human MSA brain tissues revealed pronounced region-specific inflammatory dysregulation across the cerebellum-an early, heavily affected site of pathology-and the frontal cortex (BA9), a region recruited later in the pathological staging of MSA (41–43). Here this spatial pseudotime axis denotes a regional staging gradient derived from established neuropathological staging of MSA, rather than a trajectory inferred from the present data. Comparing these two regions provides an anatomical pseudotime framework to contrast emerging cortical responses against advanced cerebellar pathology. Specifically, we observed cortical STAT1 induction and elevated immune-associated cascades in the cerebellum (66). Prior postmortem cytokine, epigenomic, and bulk proteomic studies in human MSA identified innate immune activation and inflammatory remodeling in the prefrontal cortex and affected subcortical regions (34–36, 67). Our findings build directly on this work by showing that these inflammatory signatures extend into the sarkosyl-insoluble fraction and track with post-translational alterations in α-synuclein (67, 68).

To directly test how inflammatory signaling drives these molecular changes, we exposed our MSA-seeded HEK293T α-synuclein-CFP/YFP FRET biosensor system to IFN-γ and TNF-α, which markedly amplified aggregate burden (27-fold relative to ddH_2_O-treated MSA seeds and 100-fold relative to soluble fractions), triggering mitochondrial stress, lysosomal remodeling, multi-site ubiquitination, and a redirection of α-synuclein proteolysis towards the C-terminal tail. Notably, ubiquitination in seeded cells was concentrated at K21 and K23-the same two residues modified on insoluble α-synuclein from the human MSA cerebellum-indicating that MSA seeds template a site-specific modification signature rather than generalized modification. Together, these cellular findings reveal a synergistic mechanism in which pathological seed delivery provides the conformational template while inflammatory signaling amplifies aggregation and alters proteolytic processing and modification of α-synuclein.

To interrogate these mechanisms *in vivo*, we challenged 6-month-old MBP-hαSyn MSA mice with repeated systemic LPS, an established paradigm for inducing sustained central neuroinflammation and exacerbating α-synuclein pathology (58–60). Notably, peripheral endotoxin exposure also reflects a broader pathogenic link observed in PD and related synucleinopathies, where gut dysbiosis, intestinal barrier permeability, and peripheral immune activation promote enteric and central α-synuclein aggregation and propagation (69–71). Consistent with the spatial pseudotime gradient observed in postmortem human MSA tissue, while these mice already display advanced baseline cerebellar aggregation, systemic LPS challenge triggered selective, region-specific pathological exacerbation (40). In the cerebellum-where baseline pathology is already saturated-the proteomic and cleavage footprint remained restricted. Conversely, the cortex exhibited extensive proteomic remodeling in response to LPS, accompanied by increased S129 phosphorylation and elevated human α-synuclein levels. Spatial imaging was consistent with systemic inflammation promoting the anatomical expansion of pathology beyond established cerebellar territories into forebrain and prefrontal regions. These data demonstrate a region-dependent vulnerability *in vivo*: while early-affected brain regions occupy a late, saturated pseudotime state with minimal further proteomic remodeling, peripheral inflammatory stress drives α-synuclein phosphorylation, site-specific cleavage redistribution, and pathological recruitment of early-stage, less-affected forebrain regions.

In both the biosensor assay and MBP-hαSyn mice, inflammatory stress altered the distribution of α-synuclein truncation rather than its overall extent. In biosensor cells, pro-inflammatory cytokines increased cleavage overall, but the distribution of that increase depended on the presence of pathological MSA seeds: in unseeded cells, cleavage rose comparably across the N-terminal, NAC, and C-terminal domains, whereas in seeded cells, the increase was concentrated at the C-terminal domain. In MBP-hαSyn mice, systemic LPS did not raise overall cleavage frequency but shifted cortical cleavage away from the N-terminus and towards the C-terminal boundary, most markedly at D119-P120. Proteolysis was therefore not indiscriminate in either system; in both, cleavage was concentrated at the C-terminal tail-the most accessible region of aggregated α-synuclein (**Fig. 2C, D**).

This convergence suggests a feed-forward relationship between α-synuclein seed formation and inflammation. Aggregation itself constrains where proteolysis can act, leaving the C-terminal tail as the principal accessible region. Removal of that tail relieves the intramolecular electrostatic interactions that normally limit fibrillization (55, 56). And C-terminally truncated α-synuclein accelerates aggregation in primary neuronal cultures, preformed fibril (PFF)-injected mice, and iPSC-derived neurons (72–74). Inflammation therefore directs proteolysis to the one region where removal favors further aggregation, and the α-synuclein generated in turn presents the same restricted target. Cleavage at E114-D115, which generates 1-114 α-synuclein, was detected in both the human MSA cerebellum and in cytokine-treated biosensor cells (54, 72).

Limitations of this study should be noted. First, the HEK293T α-synuclein-CFP/YFP biosensor line is a non-neural overexpression system designed to assay seeding and to capture biochemical changes and is not representative of the biology of human oligodendrocytes or neurons. Second, our *in vivo* experiment assessed a single 6-month timepoint after an acute systemic LPS challenge in MBP-hαSyn mice, capturing inflammatory exacerbation and forebrain recruitment rather than longitudinal human disease progression.

Our study, anchored in proteomic analyses of human brain tissue, shows that inflammation remodels α-synuclein and the proteome, with the human findings extended across complementary *in vitro* cellular assays and *in vivo* mouse models. Specifically, inflammatory stress synergizes with pathogenic seeds to redirect α-synuclein proteolysis towards the C-terminal tail, amplify ubiquitination and S129 phosphorylation, and drive the anatomical expansion of pathology into vulnerable forebrain regions. From a therapeutic perspective, our findings reinforce neuroinflammation as a compelling therapeutic target in MSA. Anti-inflammatory and immunomodulatory approaches are currently being pursued across neurodegenerative disorders, with MSA representing a particularly important test case due to its aggressive pathology (37). Because clinical diagnosis typically occurs after cerebellar pathology is already established, targeting inflammation-driven proteolytic remodeling and anatomical expansion offers a rational strategy to slow cortical progression. Interventions that limit this remodeling may also be relevant to related synucleinopathies such as PD and DLB, since MSA harbors highly virulent α-synuclein seeding strains.

## Methods

### Post-mortem human subjects and clinical data

Post-mortem frozen frontal cortex and cerebellum brain tissues from patients with MSA (n=17) and age-matched neurologically normal controls (CTRL, n=28) were obtained from the Harvard Brain Tissue Resource Center (HBTRC) through the NIH NeuroBioBank (U.S. Department of Health and Human Services, National Institutes of Health). Control subjects had no documented clinical history or pathological evidence of synucleinopathy, whereas all MSA subjects fulfilled established consensus neuropathological diagnostic criteria for synucleinopathy, confirmed by the presence of α-synuclein-positive glial cytoplasmic inclusions. Complete demographic parameters, neuropathological diagnoses, post-mortem intervals, and tissue metrics are provided in **Supplementary Table 1**. All pathological and clinical records were fully de-identified in accordance with institutional human research ethics guidelines.

### Sarkosyl Fractionation of human post-mortem tissue

To enrich for pathological α-synuclein, detergent-insoluble fractions were prepared via sequential biochemical extraction as described previously (38). Briefly, approximately 150mg of frozen post-mortem cortical or cerebellar tissue was homogenized in 640µl of ice-cold Tris-buffered saline (TBS) lysis buffer containing 50mM Tris-HCl (pH 7.4), 150mM NaCl, 0.5mM MgSO_4_, 10mM ethylene diamine tetraacetic acid (EDTA), 10mM egtazic acid (EGTA), 1mM dithiothreitol (DTT), 10mM Nicotinamide, 2µM Trichostatin A, phosphatase inhibitor cocktail (Sigma-Aldrich), and cOmplete protease inhibitor cocktail (Roche). Homogenization was performed using a Precellys 24 tissue homogenizer set at 5,500 rpm for three cycles of 20 s with 30 s intervening pauses. The homogenates were clarified by centrifugation at 21,000 x g (14,000 rpm) for 20 min at 4°C. The supernatant (S1) was collected and transferred to a fresh tube. The initial pellet (P1) was solubilized by adding 640µl 1X Salt Sucrose Buffer (0.8M NaCl, 10% sucrose, 10 mM Tris-HCl (pH 7.4), 1mM EDTA, 1mM EGTA, 10mM Nicotinamide, 2µM Trichostatin A, phosphatase inhibitor cocktail (Sigma-Aldrich) and protease inhibitor cocktail (Roche)), and re-homogenized using identical Precellys settings, and subjected to probe sonication (1 min, 10 sec on 5 sec off, 20% amplitude), and centrifuged at 21,000 x g for 20 min at 4°C to yield supernatant 2 (S2). To S1, 640µl of 2X Salt Sucrose Buffer was added, and to S2 and S1 a 1% final concentration of sarkosyl was added. Samples were incubated for 1.5 hours on the thermomixer (300rpm at room temperature), followed by ultracentrifugation for 1.5 hours (186,000 x g (50,000 rpm) at 4°C). The resulting supernatants representing the sarkosyl-soluble fractions were collected, while the detergent insoluble pellets containing the enriched pathological α-synuclein were washed and stored at -80°C until further processing.

### Human brain tissue preparation and Mass Spectrometry analysis

Both the sarkosyl soluble and insoluble fractions of the human tissues were processed and analyzed by LC-MS/MS (liquid chromatography (LC)-tandem mass spectrometry (MS/MS)). Sarkosyl-insoluble pellets were resuspended in pellet buffer comprising 50mM Tris-HCl (pH 7.4), 5% (w/v) sodium dodecyl sulfate (SDS), 8M urea, 10mM Nicotinamide, 2µM Trichostatin A, phosphatase inhibitor cocktail (Sigma-Aldrich), and cOmplete protease inhibitor cocktail (Roche). Resolubilization was facilitated with sonication to achieve complete resuspension of aggregate assemblies. Total protein concentrations of both soluble and insoluble fractions were determined by bicinchoninic acid assay (Pierce™ BCA Protein Assay Kit, Thermo Scientific).

Approximately 50µg of total protein per sample was digested using Solid-phase-enhanced sample preparation (SP3). Samples were diluted in 50 mM ammonium bicarbonate (ABC) and 8M Urea buffer, 10 mM DTT was added to the samples and incubated for 30 mins at 55°C at 600rpm. Alkylation was induced with the addition of 1% acrylamide and incubation at room temperature for 30 min. The alkylation reaction was quenched by adding 20 mM DTT and then incubated at room temperature. Samples were loaded onto a combination of hydrophobic and hydrophilic magnetic beads (Sera-MagTM, Cytiva Life Sciences), and binding was induced with 70% ethanol. Following incubation, the samples were washed with 2 washes of 80% ethanol, and 100% acetonitrile (ACN). Protein mixtures were digested with 12.5ng/µl trypsin (sequencing grade modified trypsin, Promega, Madison, WI) overnight at 37°C. Digested peptides were removed from the magnetic beads and acidified using formic acid (FA). Peptides were desalted using C18 microspin columns (SEMSS18V, Nest Group, MA). Vacuum-dried peptides were reconstituted in MS sample buffer (5% FA, 5% ACN).

All samples were analyzed using timsTOF Pro2 mass spectrometer coupled with ultra-high-pressure nano-flow liquid chromatography nanoElute system (Bruker Daltonics, Bremen, Germany). Peptides were loaded onto a reverse phase 25cm aurora series C18 analytical column (25cm x 75µm ID, 1.6µm C18) fitted with captive spray insert (Ionopticks, Australia). Column temperature was maintained at 50°C and mobile phase A (2% acetonitrile, and 0.1% formic acid in water) and mobile phase B (0.1% formic acid in acetonitrile) was used for the separation of peptides with 400nL/min constant flow using a linear gradient starting from 0 to 30% B in 90 min, followed by an increase to 80% B within 10 min, followed by washing and re-equilibration for 20 min. Mass spectra were acquired on a hybrid trapped ion mobility spectrometry (TIMS)-quadrupole time of flight (TOF) mass spectrometer (timsTOF Pro2) with a modified nano-electrospray CaptiveSpray ion source (Bruker Daltonics, Bremen, Germany). Mass spectrometer was operated in Parallel Accumulation SEerial Fragmentation (PASEF) mode. Full mass spectra were acquired in a mass range of 100-1700 m/z and ion mobility (1/k0) range from 0.60-1.60. 10 PASEF MS/MS scans per topN acquisition cycle were acquired.

### Immunohistological analysis of MSA human aggregates

Chromogenic immunohistochemistry was used to detect α-synuclein, phosphorylated α-synuclein, and p62/sequestosome-1. Five-micrometer thick sections were cut from formalin-fixed paraffin-embedded tissue from Brodmann Area 9 (BA9) and cerebellum from three MSA donors. The sections were mounted on slides to produce two slides per region per donor. Slides were deparaffinized and rehydrated with xylene and graded alcohol. After antigen unmasking with a citrate buffer (Sigma, cat# C9999) and incubating in Peroxidazed 1 (Biocare Medical, cat# PX968), slides were blocked with Background Punisher (Biocare Medical, cat# BP974). The slides to be incubated in LB509 were not incubated in citrate buffer and instead pretreated with Proteinase K prior to blocking (Millipore/Sigma, cat# 21627). Sections were incubated with the following primary antibodies: p62/SQSTM1 antibody (Proteintech, 1:2000 = 0.022ug/mL, rabbit polyclonal, cat# 18420-1-AP) to detect p62/SQSTM1, phospho S129 antibody (Abcam, 1:1000, rabbit monoclonal, cat# Ab51253) to detect phosphorylated α-synuclein, and LB509 antibody (Sigma/Millipore, 1:4000 = 0.25µg/mL, mouse monoclonal, cat# MABN824) to detect α-synuclein.

Slides incubated in LB509 were then incubated in MACH 4 Mouse Probe HRP (horseradish peroxidase) secondary antibody followed by MACH 4 HRP polymer (Biocare Medical, cat# M4U534L). Slides for p62 or pS129 were then incubated in MACH 3 Rabbit Probe HRP secondary antibody followed by MACH 3 HRP Polymer (Biocare Medical, cat# M3R531L). All antigens were then visualized with DAB (diaminobenzidine) peroxidase substrate; the slides were counterstained with hematoxylin, cleared, and mounted. Images from each slide were captured using a Zeiss Axio Imager M2 and Stereo Investigator software (MBF Bioscience, Williston, VT). All primary antibodies used in this study, including supplier, catalogue number, host species and dilution, are listed in **Supplementary Table 2**.

### Lentivirus production

The custom lentiviral plasmid constructs were made by GeneCopoeia (Rockville, MD). Briefly, the open reading frame encoding human wildtype α-synuclein was subcloned into the pReceiver-Lv vector under the control of the CMV (cytomegalovirus) promoter with an in-frame C-terminal fusion to EYFP or ECFP. Lentiviral vectors were packaged and produced by the Viral Core at Boston Children’s Hospital. Briefly, the transfer plasmid was co-transfected with third-generation lentiviral packaging plasmids into HEK293T cells using polyethyleneimine (PEI MAX, Polysciences). Three days after transfection, 72ml of virus-containing culture medium was clarified by centrifugation at 300 x g (1,500 rpm) for 5 min and filtered through a 0.45 µm PES (polyether sulfone) filter. Lentiviral particles were concentrated by ultracentrifugation using a Beckman Coulter ultracentrifuge equipped with a SW 32 Ti rotor for 2 h at 18,000 rpm (approximately 48,000 x g) at 4°C. The supernatant was completely aspirated, and viral pellets were gently resuspended in 150 µl of Dulbecco’s phosphate-buffered saline (DPBS) containing 0.001% Pluronic F-68. Aliquots of 10 µl were prepared and stored at -80°C until use.

### Cell culture, lentiviral transduction, FACS sorting and stable cell line generation

To generate stably expressing α-synuclein wild-type (WT) cell lines, HEK293T cells (cat# CRL-3216, ATCC) were cultured in high-glucose DMEM (ThermoFisher Scientific) supplemented with 10% (v/v) fetal bovine serum (FBS) and 1% (v/v) penicillin-streptomycin. The cells were maintained in a humidified incubator at 37°C supplied with 5% CO2 (v/v) and passaged by 0.25% trypsin-EDTA digestion and dissociation every other day. To generate a stable cell line, HEK293T cells were plated in 6-well plates and transduced the following day with a lentivirus expressing human α-synuclein WT fused to EYFP or ECFP at the C-terminus. The medium was changed 1 day after infection, and transduced cells were subcultured into a 10cm culture plate. Once fluorescent protein expression was observed in 80-90% of total cells via fluorescence microscopy, the cells were digested and dissociated as single cells using 0.25% trypsin-EDTA, pelleted by centrifugation at 300 x g (1,200 rpm) for 3 min, and resuspended in DMEM medium supplemented with 2% FBS and 1% penicillin/streptomycin. A 1ml cell suspension containing ∼ 8x10^6^ cells was subjected to FACS (Fluorescence-activated cell sorting) sorting (FACS Aria II flow cytometer, Flow Cytometry Research Facility, Boston Children’s Hospital). Single live cells exhibiting high fluorescent signal were collected and seeded into 6-well plates. Two days later, cells were dissociated into single-cell suspensions and sparsely plated on 10cm culture plates at a density of approximately 120 cells per plate for clonal isolation. After 10 days of colony expansion, individual monoclonal colonies were manually picked under a light microscope and transferred to separate wells of 96-well plates. Monoclonal stable cell lines demonstrating homogeneous, robust expression of human α-synuclein fused to YFP or CFP were expanded and cryopreserved in liquid nitrogen for downstream seeding assays.

### Cell transfections and cytokine treatment

To deliver human brain-derived α-synuclein seeds into cells, the previously generated HEK293T biosensor cell lines stably expressing human wild-type α-synuclein fused to EYFP or ECFP were maintained in complete growth medium consisting of DMEM supplemented with 10% (v/v) FBS and 1% (v/v) penicillin-streptomycin (100µg/ml). Cultures were maintained in a humidified incubator at 37°C with 5% CO_2_. Cells were seeded in 96-well optical-bottom plates at 3.5 x 10^4^ cells per well for FRET flow cytometry and fluorescence imaging or in 6-well plates at 2.0 x 10^5^ cells per well for downstream biochemical extraction and LC-MS/MS proteomics.

To evaluate seeding activity, both sarkosyl soluble and insoluble fractions were prepared from post-mortem cerebellar tissue (as previously described) from MSA patients (n=6) and controls (CTRL, n=6). For each condition, equal volumes of individual patient extracts were pooled to generate four distinct transfection pools: (1) CTRL soluble, (2) CTRL insoluble, (3) MSA soluble, and (4) MSA insoluble.

24 hours after plating, at approximately 60% to 70% confluency, the pooled brain fractions were prepared for transfection. To disperse aggregate assemblies into competent seeding units, pooled samples were sonicated in a water bath sonicator for 5 min at room temperature. Transfection complexes were prepared using Lipofectamine 2000 (Thermo Fisher Scientific) in serum-free Opti-MEM (Thermo Fisher Scientific) according to protein transfection protocols. Briefly, for each well, pooled fractions were diluted in Opti-MEM to achieve a final working dilution of 1:25 (v/v) for sarkosyl-insoluble pools or 1:100 (v/v) for sarkosyl-soluble pools in the final culture volume. In a separate tube, Lipofectamine 2000 was diluted in Opti-MEM (1µl per well for 96-well plates; 5µl per well for 6-well plates) and incubated for 5 min at room temperature. The diluted brain fractions and Lipofectamine reagents were mixed at 1:1 ratio, incubated for 20 min at room temperature to allow lipid-protein transduction complexes to assemble, and added dropwise directly to the cell culture medium.

Two hours following sample transfection, half of the culture medium was replaced with fresh complete DMEM prior to cytokine treatment to minimize transfection-associated cellular stress. For cytokine stimulation, recombinant human IFN-γ (interferon-gamma) and TNF-α (tumor necrosis factor-alpha) (Peprotech, Cranbury, NJ) were added directly to the culture medium at the final concentration of 50ng/ml for each individual cytokine. An equivalent volume of sterile endotoxin-free ddH_2_O was added to control wells as vehicle control.

### Förster Resonance Energy Transfer (FRET) flow cytometry biosensor analysis

FRET flow cytometry was performed to quantify intracellular α-synuclein aggregate seeding in HEK293T biosensor cells. For these assays, HEK293T cells stably expressing α-synuclein fused to CFP alone, YFP alone, or co-expressing both CFP or YFP were seeded in 96-well plates. Single-color CFP- and YFP-expressing cells were included in each run to establish compensation and baseline gating thresholds. Following transfection and cytokine treatment for 72h, cells were dissociated using 0.25% trypsin-EDTA and transferred to a round-bottom 96-well plate. Cells were pelleted by centrifugation at 300 x g for 5 min and fixed in 2% paraformaldehyde (PFA) in PBS (phosphate-buffered saline) for 15 min at room temperature. Cells were subsequently pelleted at 300 x g for 5 min and resuspended in DPBS for flow cytometric analysis. FRET acquisition was conducted on a BD LSR II Special Order Research Product (SORP) flow cytometer (BD Biosciences, San Jose, CA) at the Boston Children’s Hospital Flow Cytometry Core using a previously validated FRET biosensor gating strategy, with minor modifications (39).

Intact live cells were first identified using forward scatter area (FSC-A) versus side scatter area (SSC-A), and single cells were subsequently gated using FSC-A versus forward scatter height (FSC-H) to exclude doublets. Excitation and emission parameters were established to distinguish true FRET from spectral bleed-through, including the donor CFP channel excited with a 405 nm violet laser and captured with a 450/50 nm filter, the direct acceptor YFP channel excited with a 488 nm blue laser and captured with a 530/30 nm filter, and the sensitized acceptor FRET channel excited with a 405 nm violet laser and captured through a 525/50 nm bandpass filter. False-positive FRET signals resulting from donor bleed-through and direct acceptor cross-excitation were gated out using cells expressing YFP alone or CFP alone, as well as vehicle- and Lipofectamine-only controls, after which the established FRET-positive gate was applied uniformly across all experimental conditions. For each sample, the percentage of FRET-positive cells representing seeding frequency and the Integrated FRET Density (IFD), defined as the percentage of FRET-positive cells multiplied by the median fluorescence intensity of the FRET-positive population, were determined. A total of 10,000 single-cell events were acquired per well, all conditions were evaluated in biological triplicates across independent experiments, and data analysis was performed using FlowJo software version 10 (FlowJo LLC/Tree Star, Ashland, OR).

### Cell line sample preparation and LC-MS/MS proteomic analysis

Detailed workflows for cell harvesting, biochemical fractionation, and mass spectrometric processing are outlined in **Supplementary Fig. 2**. Briefly, HEK293T biosensor cells cultured in 6-well plates were transfected with CTRL or MSA soluble and insoluble brain fractions and treated with pro-inflammatory cytokines (IFN-γ and TNF-α, 50ng/ml each) or ddH_2_O for 72h. Unseeded cells (NoSeeds) treated with either ddH_2_O or cytokines were maintained in parallel as negative seeding controls. Cells were washed and harvested in ice-cold 0.01M PBS using cell scrapers, pelleted, and lysed in ice-cold RIPA (radioimmunoprecipitation assay) lysis and extraction buffer (Thermo Fisher Scientific) supplemented with cOmplete protease inhibitor cocktail (Roche), PhosSTOP phosphatase inhibitor cocktail (Roche), and 1% (w/v) sarkosyl. Following a 50 min incubation on ice to ensure thorough lysis and detergent solubilization, samples were sonicated for 30 s using a microtip probe sonicator (Qsonica, Newton, CT) and clarified by centrifugation at 16,000 x g (12,000 rpm) for 15 min at 4°C. Supernatants were collected as the detergent-soluble fraction, while the remaining pellets were resuspended in pellet buffer as described above to constitute the detergent-insoluble fraction. Total protein concentration across soluble and insoluble fractions were determined using the bicinchoninic acid assay (Pierce BCA Protein Assay Kit, Thermo Fisher Scientific). Approximately 50µg of total protein per sample was processed using SP3 magnetic beads, reduced, alkylated, and digested overnight with sequencing-grade modified trypsin as detailed in the human tissue processing protocol. Digested peptide mixtures were desalted using C18 microspin columns (SEMSS18V, Nest Group) and analyzed on the timsTOF Pro 2 mass spectrometer coupled to the nanoElute liquid chromatography system under the identical chromatographic gradients, trapped ion mobility parameters, and PASEF acquisition settings described above.

### Immunofluorescence cell staining and microscopy imaging

For immunofluorescence cell staining, culture medium was aspirated, and cells were fixed with 4% PFA in 0.01M PBS for 20 min at room temperature. Following three washes with 0.01M PBS, cells were permeabilized with 0.15% (v/v) Triton X-100 in 0.01M PBS for 10 min and subsequently incubated in blocking buffer consisting of 8% (v/v) normal goat serum, 1% (w/v) BSA, and 0.15% Triton X-100 in 0.01M PBS for 1 h at room temperature. To characterize α-synuclein pathology and ubiquitination within seeded aggregates, cells were incubated overnight at 4°C with the following primary antibodies diluted in blocking buffer: rabbit monoclonal anti-phospho-S129-α-synuclein (clone EP1536Y, cat# ab51253, Abcam, Cambridge, UK; 1:100), mouse monoclonal anti-ubiquitinated protein conjugates (clone FK2, cat# 04-263, Millipore Sigma; 1:100) and mouse monoclonal anti-α-synuclein (clone 42/Syn1, epitope residues 91-99, cat# 610787, BD Biosciences; 1:100). Following five washes with 0.01M PBS, cells were incubated for 1h at room temperature with species-matched secondary antibodies: Alexa Fluor 568 goat anti-mouse IgG (H+L) and Alexa Fluor 647 goat anti-rabbit IgG (H+L) (Thermo Fisher Scientific/Invitrogen; 1:500). After five washes with 0.01M PBS, cell nuclei were counterstained with 4’,6-diamidino-2-phenylindole (DAPI, 1µg/ml). Immunostained cells in 96-well plates were imaged using a Nikon Eclipse Ti inverted fluorescence microscope equipped with CoolSNAP HQ2 CCD camera (Photometrics, Tucson, AZ) and Nikon NIS-Elements software (Nikon, Melville, NY). Images were acquired as stitched montages composed of 6x 6 adjacent fields covering the entire area of each well using a 10X Plan Apo objective. Morphological image analyses were performed using Fiji/ImageJ (version 1.53c, NIH, Bethesda, MD), and cropped fields of 300 x300 pixels were extracted to generate representative images. All primary antibodies used in this study, including supplier, catalogue number, host species and dilution, are listed in **Supplementary Table 2**.

### MSA mouse model (MBP-hαSyn MSA line)

Transgenic MBP-hαSyn mice, which overexpress human wild-type α-synuclein (SNCA) under the control of the murine myelin basic protein (MBP) promoter to drive oligodendrocyte-specific expression, were used as an *in vivo* model of MSA. In this model, α-synuclein pathology originates in the cerebellum, where oligodendroglial cytoplasmic inclusions form early in white matter tracts, and subsequently propagates into the basal ganglia and cortical regions with age (40). A breeding colony was maintained on a BDF1 genetic background under specific pathogen-free conditions (12:12 h light/dark cycle, 20–24 °C, 40–60% humidity) with *ad libitum* access to food and water. Mice were group-housed (2–5 per cage) and included both sexes. Mouse genotypes were confirmed by Transnetyx Inc. (Cordova, TN) using standard qPCR-based assays. All experimental procedures were conducted in accordance with institutional IACUC (Institutional Animal Care and Use Committee)/ethical guidelines (protocol 00002778) and complied with ARRIVE (Animal Research: Reporting of In Vivo Experiments) recommendations.

### PBS and LPS treatment of MBP-hαSyn mice

To evaluate the effects of systemic peripheral inflammation on central pathology, 6-month-old MBP-hαSyn mice were treated with either sterile PBS or lipopolysaccharide (LPS). LPS (Escherichia coli serotype O55:B5; Sigma-Aldrich, cat#L2880) was freshly prepared in sterile PBS before each injection and administered intraperitoneally (i.p.) at a dose of 0.75 mg/kg body weight in approximately 100μl once daily for 7 consecutive days. Control animals received volume-matched injections of sterile PBS. Mice were randomly assigned to each treatment group (PBS, n = 7; LPS, n = 9; mixed sexes). Both sexes were included in each group (PBS: 5 male, 2 female; LPS: 6 male, 3 female). Group sizes were insufficient to assess sex as a biological variable, and data were pooled across sexes. Body weight and clinical status were monitored daily by an experimenter blinded to group allocation, assessing posture, grooming, activity, and responsiveness. LPS-treated mice exhibited transient sickness behavior, including a 10 to 20% reduction in body weight by Day 7, while PBS-treated animals showed no adverse effects (**Supplementary Fig. 4**). No animals met humane endpoint criteria or were excluded from subsequent analyses.

On Day 8, mice were anesthetized with isoflurane and terminal transcardial perfusion was performed with ice-cold PBS. Brains were immediately removed and sagittally hemisected: one hemisphere was immersion-fixed in 4% PFA in PBS for 48 h at 4°C and cryoprotected in sucrose, embedded in OCT compound, and processed for immunofluorescence staining, while the contralateral hemisphere was micro dissected into cortex and cerebellum, snap frozen on dry ice, and stored at −80 °C for subsequent proteomic analysis. All animal experiments were conducted under protocols approved by the institutional IACUC and were performed in compliance with the ARRIVE guidelines.

### Mouse brain tissue preparation and MS analysis

Cortex and cerebellum samples from MBP-hαSyn mice were processed following the same initial homogenization protocol as described for human brain tissue. Approximately 90 mg of frozen cerebellum and 200 mg of cortex (forebrain tissue) were homogenized in ice-cold TBS lysis buffer (50 mM Tris-HCl, pH 7.4, 150 mM NaCl, 0.5 mM MgSO_4_, 10 mM EDTA, 10 mM EGTA, 1 mM DTT, 10 mM nicotinamide, 2 µM trichostatin A, phosphatase inhibitor cocktail (Sigma-Aldrich), and cOmplete protease inhibitor cocktail (Roche)) at a buffer volume equivalent to 5-fold the wet tissue weight using a Precellys 24 tissue homogenizer (5,500 rpm, three cycles of 20 s with 30 s intervening pauses at 4 °C). Homogenates were clarified by centrifugation at 21,000 x g (14,000 rpm) for 20 min at 4 °C, and the resulting supernatant representing the TBS-soluble fraction was collected. Sarkosyl fractionation was evaluated in MBP-hαSyn brain but did not enrich α-synuclein in the insoluble fraction at this age, consistent with aggregates that are less mature than human glial cytoplasmic inclusions. TBS-soluble fractions were therefore analyzed to capture α-synuclein species without partitioning losses. Total protein concentration was determined using the bicinchoninic acid assay (Pierce BCA Protein Assay Kit, Thermo Fisher Scientific).

Protein cleanup and digestion were automated on an Opentrons Flex liquid handling platform using a customized magnetic SP3 protocol. The robotic workflow included binding proteins to paramagnetic beads (Sera-Mag SpeedBeads, Cytiva Life Sciences), sequential ethanol washes, and on-deck buffer exchange. Proteins were reduced with 10 mM DTT at 55 °C, alkylated with 1% (w/v) acrylamide at room temperature in the dark, and digested overnight with sequencing-grade modified trypsin (Promega, Madison, WI) at 37 °C. Peptides were then loaded directly onto Evotips (Evosep Biosystems, Odense, Denmark) according to the manufacturer’s instructions for online desalting and analyzed by LC-MS/MS on a timsTOF HT mass spectrometer.

All samples were analyzed using a timsTOF HT mass spectrometer (Bruker Daltonics, Bremen, Germany) coupled to an Evosep One liquid chromatography system (Evosep Biosystems). Peptides were separated using the standard 30 samples per day (30 SPD) gradient mode on an end-fitted PepSep analytical column (15 cm length x 75 µm inner diameter, 1.5 µm particle size, part # 1893625, Bruker Daltonics / Evosep).

The mass spectrometer was operated in data-dependent acquisition Parallel Accumulation–Serial Fragmentation (DDA-PASEF) mode. Ten PASEF MS/MS scans were triggered by the acquisition cycle. DDA-PASEF parameters included a mass-to-charge ratio (m/z) range of 100 to 1,700, an inverse reduced mobility (1/K_0_) range of 0.70 to 1.30 V ⋅ s/cm^2^, and an accumulation and ramp time of 100 ms, yielding an estimated total cycle duration of 1.17 s. The target intensity per individual PASEF precursor was set to 10,000 counts, and mobility-dependent collision energy ramping was set to 59 eV at 1/*K*_0_ of 1.60 V ⋅ s/cm^2^ and 20 eV at 1/*K*_0_ of 0.70 V ⋅ s/cm^2^, with collision energies linearly interpolated between these two 1/*K*_0_ setpoints. Precursor ions with charge states from 1 to 5 were selected for fragmentation (singly charged precursors were excluded), with dynamic exclusion set to 0.4 min. Data acquisition was controlled by timsControl software (version 6.0, Bruker Daltonics), and raw spectra were inspected using DataAnalysis software (version 6.1, build 452.3.0, Bruker Daltonics) prior to database searching.

### Immunofluorescence staining of mouse brain tissue

Contralateral half-brains from PBS- and LPS-treated MBP-hαSyn mice were immersion-fixed in 4% paraformaldehyde (PFA) in 0.01 M PBS at 4 °C overnight, cryoprotected in graded sucrose solutions ending at 30% (w/v) sucrose, and embedded in optimal cutting temperature (OCT) compound (Tissue-Tek, Sakura Finetek, Torrance, CA). Sagittal sections of 14 µm thickness were cut using a cryostat (Thermo Fisher Scientific) and mounted onto Superfrost Plus glass slides (Thermo Fisher Scientific).

For immunostaining, sections were washed in PBS, permeabilized in 0.3% (v/v) Triton X-100 (cat# T8787, Sigma-Aldrich) in PBS, and blocked with 5% (w/v) bovine serum albumin (BSA, cat# A3294, Sigma-Aldrich) for 1 h at room temperature before overnight incubation at 4 °C with primary antibodies diluted in blocking buffer. The following primary antibodies were used: rabbit monoclonal anti-phospho-S129 α-synuclein (clone EP1536Y, cat# ab51253, Abcam, Cambridge, UK; 1:200) and mouse monoclonal anti-α-synuclein (clone 42/Syn1, epitope residues 91-99, cat# 610787, BD Biosciences, San Jose, CA; 1:200). After washing extensively with PBS, sections were incubated for 1 h at room temperature with species-specific fluorescent secondary antibodies: Alexa Fluor 488 goat anti-mouse IgG (H+L) (cat# A-11001, Thermo Fisher Scientific; 1:500) and Alexa Fluor 568 goat anti-rabbit IgG (H+L) (cat# A-11036, Thermo Fisher Scientific; 1:500). Nuclei were counterstained with DAPI (cat# 62248, Thermo Fisher Scientific), and cover slipped using Fluoromount-G (cat# 0100-01, Southern Biotech, Birmingham, AL).

Whole-slide images were acquired using a Revvity Opera Phenix Plus High-Content Screening System (Revvity, Waltham, MA) to capture global pathology, while higher-resolution images were obtained on a Zeiss LSM 880 or Axio Imager.Z2 equipped with an Apotome/confocal system using a 20 X objective to assess regional and cellular distribution. Imaging parameters, including laser power, exposure time, and detector gain, were maintained constant across all experimental groups to enable valid visual comparison. All primary antibodies used in this study, including supplier, catalogue number, host species and dilution, are listed in **Supplementary Table 2**.

### Proteomic database searching, bioinformatics and statistical analysis

DDA-PASEF raw files were processed using MSFragger within the FragPipe computational platform (version 23.0) for global proteome profiling, post-translational modification (PTM) site localization, and proteolytic cleavage analyses, and MASCOT (version 2.6.1, Matrix Science, London, UK) was used in parallel for validation of specific PTM identifications in human post-mortem brain samples. Tandem mass spectra were searched against the UniProtKB/Swiss-Prot database (January 2021) human canonical reference proteome, which was supplemented with custom entries encoding full-length human wild-type α-synuclein fused with C-terminal EYFP or ECFP tags. For mouse brain analyses, spectra were searched against the UniProtKB/Swiss-Prot *Mus musculus* canonical database (downloaded January 2024) supplemented with exogenous human α-synuclein sequence. Because MBP-hαSyn mice express human α-synuclein on an endogenous mouse α-synuclein background, α-synuclein peptides were assigned to a species only where they spanned a residue at which the two sequences differ; the informative positions among the peptides detected here were 53 (A in human, T in mouse), 87 (S in human, N in mouse) and 121-122 (D-N in human, G-S in mouse). Peptides containing no such position were reported as common to both species.

Search parameters for human and cell line datasets specified strict trypsin specificity allowing up to two missed cleavages, cleavage after lysine (K) and arginine (R), a precursor mass tolerance of 20 ppm, and a fragment mass tolerance of 20 ppm. Variable modifications included oxidation of methionine (M), protein N-terminal acetylation, acetylation of lysine (K), serine (S) and threonine (T), phosphorylation of serine (S), threonine (T), and tyrosine (Y), and ubiquitination of lysine (GlyGly). Propionamide (+71.0371 Da) on cysteine (C) was set as a fixed modification. For mouse brain datasets, parameters were identical except that carbamidomethylation (+57.0215 Da) of cysteine was designated as the fixed modification. Minimum peptide length was set to six amino acids, and false discovery rates (FDR) were controlled at less than 1% at both the peptide-spectrum match (PSM) and protein levels using the target-decoy approach in Percolator. To identify endogenous and pathological proteolytic cleavage fragments, a semi-tryptic search allowing for non-tryptic terminus was performed across all α-synuclein identifications.

Bioinformatic processing and statistical testing were conducted in Perseus (version 2.0.5.0, Max-Planck Institute of Biochemistry), GraphPad Prism (version 10.3.1, GraphPad Software, Boston, MA), and R (version 4.3.0). For differential expression testing across human brain tissues, biosensor cells, and MBP-hαSyn mice, protein groups were filtered to remove reverse decoy hits, potential contaminants, and protein identified solely by modified sites. Label-free quantification (LFQ) or MaxLFQ intensity values were Log_2_-transformed, and data matrices were filtered to retain only proteins with at least 70% valid values across biological replicates in at least one experimental group without missing value imputation. Two-tailed Student t-tests or Welch t-tests were used to define differentially abundant proteins. Volcano plots display unadjusted p-values, with dashed lines at p < 0.05 and Log₂ fold change ± 0.5. Permutation-based FDR (S₀ = 0.1, 250 permutations) was applied separately to determine the number of proteins surviving correction at FDR < 0.05, as reported in the Results.

Cross-dataset proteomic overlaps among experimental conditions were evaluated and visualized as a four-way Venn diagram using the R package VennDiagram (version 1.7.3). Biological pathway and disease enrichment analyses for human MSA datasets were performed using Ingenuity Pathway Analysis (IPA, version 2022.3, Qiagen) applying an FDR threshold of less than 0.05 and using Log_2_ fold change values as the core numerical parameter. Functional Gene Ontology (GO) enrichment was conducted in R using clusterProfiler (version 4.20.0) with the org.Hs.eg.db annotation package. For regional comparisons between MSA cerebellum and cortex, differentially abundant proteins (adjusted p-value less than 0.05) were segregated by direction of regulation. The enrichGO function was executed using human Entrez Gene identifiers and restricted to GO Biological Process terms, evaluating enrichment against the background proteome universe consisting of all quantified proteins in the respective dataset. Multiple hypothesis testing was adjusted using the Benjamini-Hochberg procedure with adjusted p value and q value cutoffs set to 0.05. Semantic redundancy among enriched GO terms was minimized using the simplify function with a semantic similarity cutoff of 0.7, preserving the most statistically robust representative terms. Immune- and neuroinflammation-related pathways enriched in MSA cerebellum relative to cortex were plotted as -Log_10_ of the raw enrichment p value. The same over-representation approach was applied to the biosensor cell and mouse cortex datasets, using the org.Hs.eg.db and org.Mm.eg.db annotation packages respectively, with GO Biological Process, Cellular Component and Molecular Function categories included. KEGG pathway enrichment for the mouse cortex dataset was performed using the enrichKEGG function with the mmu organism code. In each case, enrichment was evaluated against a background of all proteins quantified in the respective dataset, with Benjamini-Hochberg correction and an adjusted p-value cutoff of 0.05.

Spatial mapping of PTM distributions and proteolytic cleavage sites across α-synuclein was generated in R. A domain architecture model was rendered using ggplot2 (version 3.5.2), partitioning the 140-amino acid sequence into the N-terminal lipid-binding domain (residues 1 to 60), the non-amyloid-β component (NAC) hydrophobic core domain (residues 61 to 95), and the acidic C-terminal tail (residues 96 to 140). Cleavage junctions and modification coordinates were mapped directly onto the primary sequence according to validated peptide spectrum matches. Frequency heatmaps of cleavage and PTM sites were constructed using the pheatmap package (version 1.0.13) coupled with RColorBrewer (version 1.1-3). Quantitative expression profiles of candidate targets were presented as box-and-whisker plots depicting individual biological replicates, medians, and minimum to maximum distributions in GraphPad Prism, with inter-group statistical differences evaluated by two-tailed Student t-tests, one-way ANOVA, or two-way ANOVA followed by appropriate post-hoc multiple comparison tests (Tukey or Dunnett) at a significance threshold of p less than 0.05. Regional comparisons between MSA cortex and cerebellum were analyzed using unpaired tests, as missing values precluded complete case pairing for all proteins. The distribution of LPS-induced change across α-synuclein domains was compared by exact permutation test on the difference in mean change between N-terminal sites and the remainder of the sequence, enumerating all possible site assignments. Site-level comparisons of cleavage detection frequency were performed by Fisher’s exact test without correction for multiple testing and are reported as nominal p-values.

## Abbreviations

ABC: Ammonium bicarbonate;
ACN: Acetonitrile;
ANOVA: Analysis of variance;
APOL2: Apolipoprotein L2;
ARRIVE: Animal Research: Reporting of In Vivo Experiments;
B2MG: Beta-2-microglobulin;
BA9: Brodmann area 9;
BBB: Blood-brain barrier;
BCA: Bicinchoninic acid;
BSA: Bovine serum albumin;
C1QA/B/C: Complement C1q subcomponent subunits A, B, and C;
C4B: Complement C4-B;
CCD: Charge-coupled device;
CFP: Cyan fluorescent protein;
CMV: Cytomegalovirus;
CNS: Central nervous system;
CTRL: Control;
CTSC: Cathepsin C;
CTSD: Cathepsin D;
CTSH: Cathepsin H;
DAB: 3,3’-Diaminobenzidine;
DAPI: 4’,6-Diamidino-2-phenylindole;
DDA: Data-dependent acquisition;
ddH_2_O: Double-distilled water;
DLB: Dementia with Lewy bodies;
DMEM: Dulbecco’s modified Eagle medium;
DPBS: Dulbecco’s phosphate-buffered saline;
DTT: Dithiothreitol;
ECFP: Enhanced cyan fluorescent protein;
EDTA: Ethylenediaminetetraacetic acid;
EGTA: Ethylene glycol tetraacetic acid;
EYFP: Enhanced yellow fluorescent protein;
FA: Formic acid;
FACS: Fluorescence-activated cell sorting;
FBS: Fetal bovine serum;
FDR: False discovery rate;
FRET: Förster resonance energy transfer;
FSC-A: Forward scatter area;
FSC-H: Forward scatter height;
GCI: Glial cytoplasmic inclusion;
GO: Gene Ontology;
GPX1: Glutathione peroxidase 1;
GPX4: Glutathione peroxidase 4;
HBTRC: Harvard Brain Tissue Resource Center;
HLA-A/B: Human leukocyte antigen class I histocompatibility antigens A and B;
HRP: Horseradish peroxidase;
hSNCA: Human α-synuclein;
IACUC: Institutional Animal Care and Use Committee;
IFD: Integrated FRET density;
IFIT1: Interferon-induced protein with tetratricopeptide repeats 1;
IFIT3: Interferon-induced protein with tetratricopeptide repeats 3;
IFN-γ: Interferon-gamma;
IGHG2: Immunoglobulin heavy constant gamma 2;
IGHG3: Immunoglobulin heavy constant gamma 3;
IL: Interleukin;
i.p.: Intraperitoneal;
IPA: Ingenuity Pathway Analysis;
iPSC: Induced pluripotent stem cell;
JAK1: Janus kinase 1;
LBD: Lewy body disorder;
LC-MS/MS: Liquid chromatography–tandem mass spectrometry;
LFQ: Label-free quantification;
LGALS3BP: Galectin-3-binding protein (lectin galactoside-binding soluble 3 binding protein);
LPS: Lipopolysaccharide;
LTA4H: Leukotriene A4 hydrolase;
MBP: Myelin basic protein;
MHC: Major histocompatibility complex;
MS: Mass spectrometry;
MSA: Multiple system atrophy;
mSNCA: Murine α-synuclein;
MYADM: Myeloid-associated differentiation marker;
NAC: Non-amyloid-β component;
NEFH: Neurofilament heavy polypeptide;
NEFL: Neurofilament light polypeptide;
NEFM: Neurofilament medium polypeptide;
NF-κB2: Nuclear factor kappa-B subunit 2;
NIH: National Institutes of Health;
OCT: Optimal cutting temperature;
OPTN: Optineurin;
PASEF: Parallel accumulation–serial fragmentation;
PBS: Phosphate-buffered saline;
PD: Parkinson’s disease;
PES: Polyethersulfone;
PFA: Paraformaldehyde;
PFF: Preformed fibril;
pS129: Phosphorylated serine 129;
PSM: Peptide-spectrum match;
PSMB8/9/10: Proteasome 20S subunits beta 8, 9, and 10;
PSME1/2: Proteasome activator complex subunits 1 and 2;
PTM: Post-translational modification;
qPCR: Quantitative polymerase chain reaction;
RIPA: Radioimmunoprecipitation assay;
SDS: Sodium dodecyl sulfate;
SNCA: Synuclein alpha (gene);
SORP: Special Order Research Product;
SP3: Single-pot, solid-phase-enhanced sample preparation;
SPD: Samples per day;
SQSTM1: Sequestosome-1;
SSC-A: Side scatter area;
STAT1/3/5B: Signal transducer and activator of transcription 1, 3, and 5B;
TBS: Tris-buffered saline;
TIMS: Trapped ion mobility spectrometry;
TNF-α: Tumor necrosis factor-alpha;
TOF: Time-of-flight;
VDAC1/2: Voltage-dependent anion-selective channel proteins 1 and 2;
VWF: von Willebrand factor;
WT: Wild-type;
YFP: Yellow fluorescent protein.

## Ethics approval and consent to participate

Postmortem frontal cortex (BA9) and cerebellum from MSA patients (n = 17) and age-matched controls (n = 28) were obtained from the Harvard Brain Tissue Resource Center (HBTRC), McLean Hospital, through the NIH NeuroBioBank. Donors or their next of kin provided written informed consent for the use of their biomaterials in scientific research. Research using de-identified tissue from deceased individuals does not constitute human subjects research, and the need for Institutional Review Board approval was therefore waived. All animal procedures were approved by the Boston Children’s Hospital IACUC (protocol 00002778) and are reported in compliance with the ARRIVE guidelines.

## Consent for publication

All human data presented are fully de-identified and contain no individually identifiable information. Consent for the research use of donated tissue was obtained from donors or their next of kin by the Harvard Brain Tissue Resource Center.

## Data Availability

The mass spectrometry proteomics data generated and analyzed during the current study are available from the corresponding author on reasonable request and will be deposited in the ProteomeXchange Consortium via the PRIDE partner repository upon publication. Custom R scripts used for data analysis and the HEK293T α-synuclein-CFP/YFP biosensor cell lines generated in this study are available from the corresponding author on reasonable request.

## Supplemental Data

This article contains supplemental data.

## Author Contributions

Conceptualization, J.A.S., S.G., and H.F.; Data curation, S.G., H.F., D.B. and M.K.; Formal analysis, S.G., H.F., D.B. and M.K.; Funding acquisition, J.A.S.; Investigation, S.G., H.F., J.X., J.S., L.C., M.K., S.B. and E.L.; Methodology, S.G., H.F., L.C., M.K., S.B., and J.A.S.; Project administration, S.G. and J.A.S.; Resources, L.C., S.B. and J.A.S.; Software, S.G., H.F., D.B. and M.K.; Supervision, J.A.S.; Validation, S.G., H.F., D.B., and M.K.; Visualization, S.G., H.F. and D.B.; Writing-original draft, S.G. and H.F., with input from J.A.S. All authors approved the final version of the paper.

## Acknowledgments

Postmortem human cortex and cerebellum tissue specimens were obtained from the Harvard Brain Tissue Resource Center (HBTRC), acquired through the NIH NeuroBioBank (U.S. Department of Health and Human Services, National Institutes of Health). We express our profound gratitude to the postmortem brain donors and their families, whose generosity made this work possible. We thank the Animal Resources at Children’s Hospital (ARCH) staff, veterinary teams, and animal care technicians for essential support with housing and care for the mouse colony. We acknowledge the Boston Children’s Hospital (BCH) Viral Core for custom lentivirus production, the BCH Flow Cytometry Research Facility for cell sorting and flow cytometry, and the BCH Imaging Core for confocal and high-content microscopy support. We also thank the members of the Steen Laboratory for critical discussions and expert technical assistance.

