## Supplementary Figures 1-6 and Tables 1-2 for "Inflammatory Stress Reshapes the Proteome and Drives α-Synuclein C-terminal Truncation, Post-Translational Modification, and Aggregation in Multiple System Atrophy"

1. F.M. Kirby Neurobiology Center, Department of Neurobiology, Boston Children’s Hospital, Harvard Medical School, Boston, MA 02115, USA
2. Harvard Brain Tissue Resource Center (HBTRC), McLean Hospital, Belmont, MA 02478, USA
3. Department of Pathology, Boston Children’s Hospital, Harvard Medical School, Boston, MA 02115, USA
4. Contributed equally to the manuscript

Corresponding author: Judith Steen (email: Judith.steen@childrens.harvard.edu)

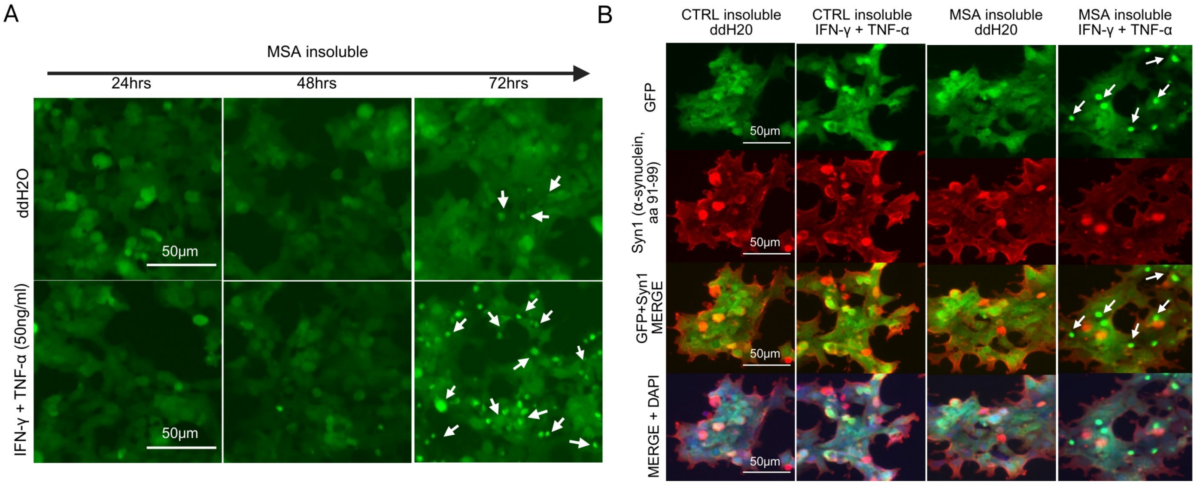



**Supplementary Figure 1. Cytokines increase α-synuclein inclusion burden at 72 hours and reduce Syn1 reactivity.** (A) CFP/YFP-positive α-synuclein puncta (green, white arrows) in MSA insoluble–transfected cells appear only after 72 hours under both conditions; cytokine treatment increases their number at that timepoint but does not bring forward their appearance. (B) Co-immunostaining at 72 hours shows that CFP/YFP-positive puncta (green, white arrows) induced by MSA-insoluble seeds and cytokine treatment display minimal overlap with α-synuclein stained by Syn1 (aa 91–99, red), whose epitope spans the C-terminal boundary of the ordered filament core, consistent with steric masking of that region in aggregated α-synuclein. Nuclei are counterstained with DAPI (blue). Scale bars = 50 μm. Created in BioRender. https://BioRender.com/axjd489

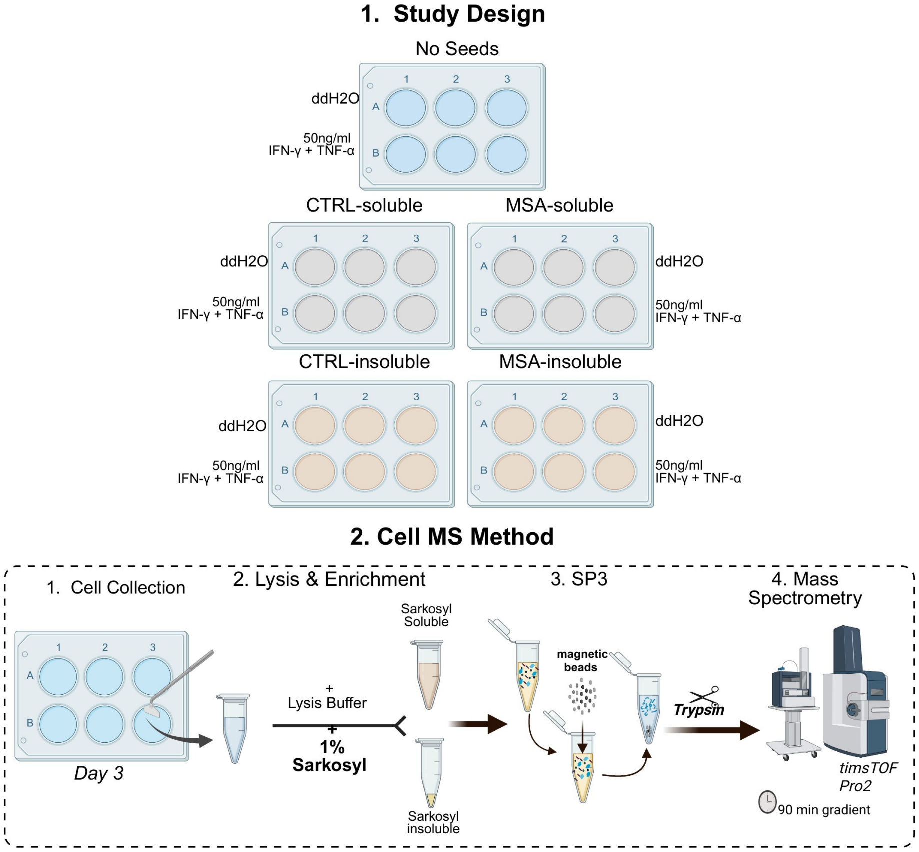


**Supplementary Figure 2. Cell collection, enrichment, and MS preparation workflow.** Biosensor cells were plated in 6-well plates, transfected with samples, and treated with dd$H_2O$ or IFN-γ + TNF-α. Cells were collected, lysed using RIPA Buffer with 1% Sarkosyl for α-synuclein enrichment and sample fractionation. Both fractions underwent SP3 and trypsin digestion for mass spectrometry analysis. Created in BioRender. https://BioRender.com/axjd489

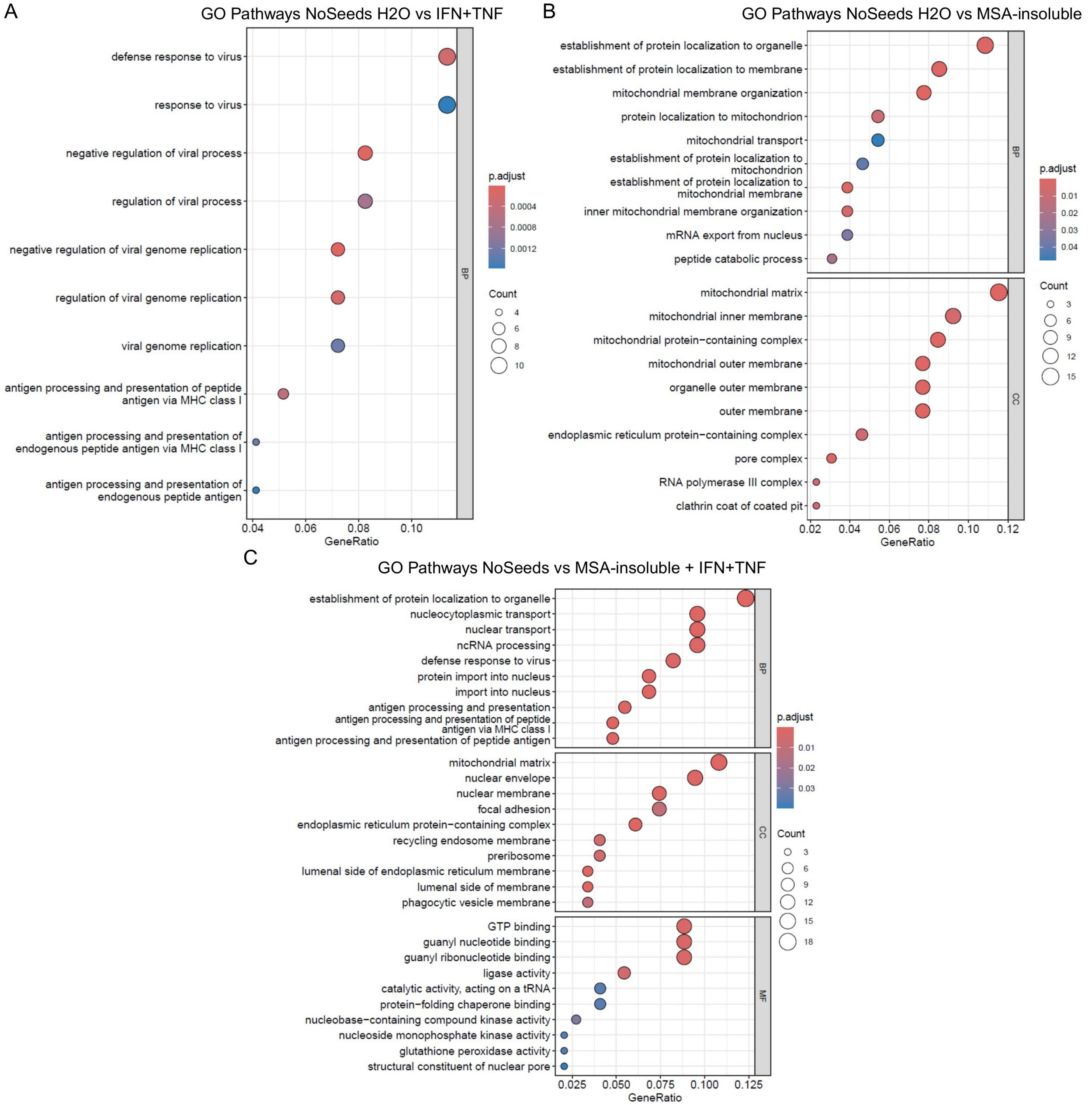


**Supplementary Figure 3. GO term enrichment across cellular conditions.** Bubble plots depict GO terms significantly enriched among upregulated proteins in each cellular condition relative to untreated control cells (NoSeeds + $H_2O$); bubble size indicates gene count, and color indicates the adjusted p-value. Enrichment was evaluated against a background of all proteins quantified in the respective dataset. (A) Biological process terms enriched in cytokine-treated NoSeeds cells. (B) Biological process and cellular component terms enriched in cells transfected with MSA-insoluble α-synuclein seeds. (C) Biological process, cellular component and molecular function terms enriched in cells receiving combined MSA-seed transfection and cytokine treatment. Enrichment was assessed by over-representation analysis (clusterProfiler enrichGO, hypergeometric test) against a background of all proteins quantified in the respective dataset, with Benjamini-Hochberg correction (adjusted $p < 0.05$). Created in BioRender. https://BioRender.com/axjd489

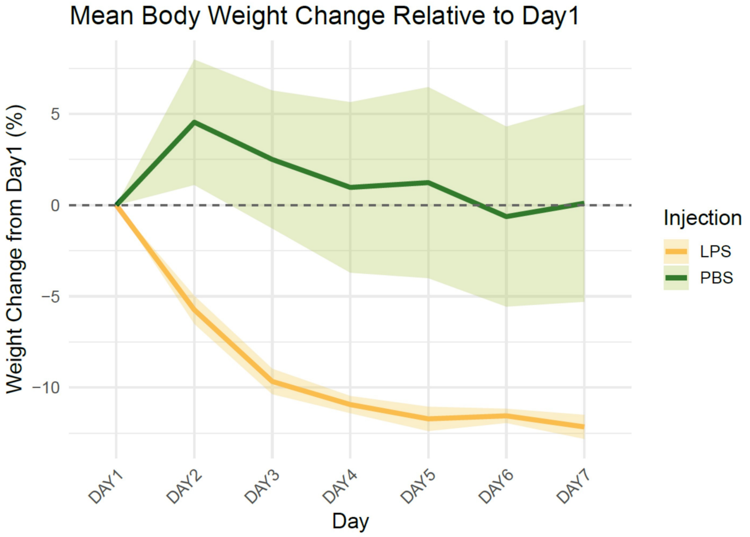


**Supplementary Figure 4. LPS injections cause body weight loss in MSA mice.** Percentage body weight changes relative to Day 1 in mice treated with PBS (n = 7) or LPS (n = 9). Lines show group means and shaded regions show SD. PBS-treated mice showed minor fluctuations in weight over time, whereas LPS-treated mice lost more than 10% of body weight by Day 7. Created in BioRender. https://BioRender.com/axjd489

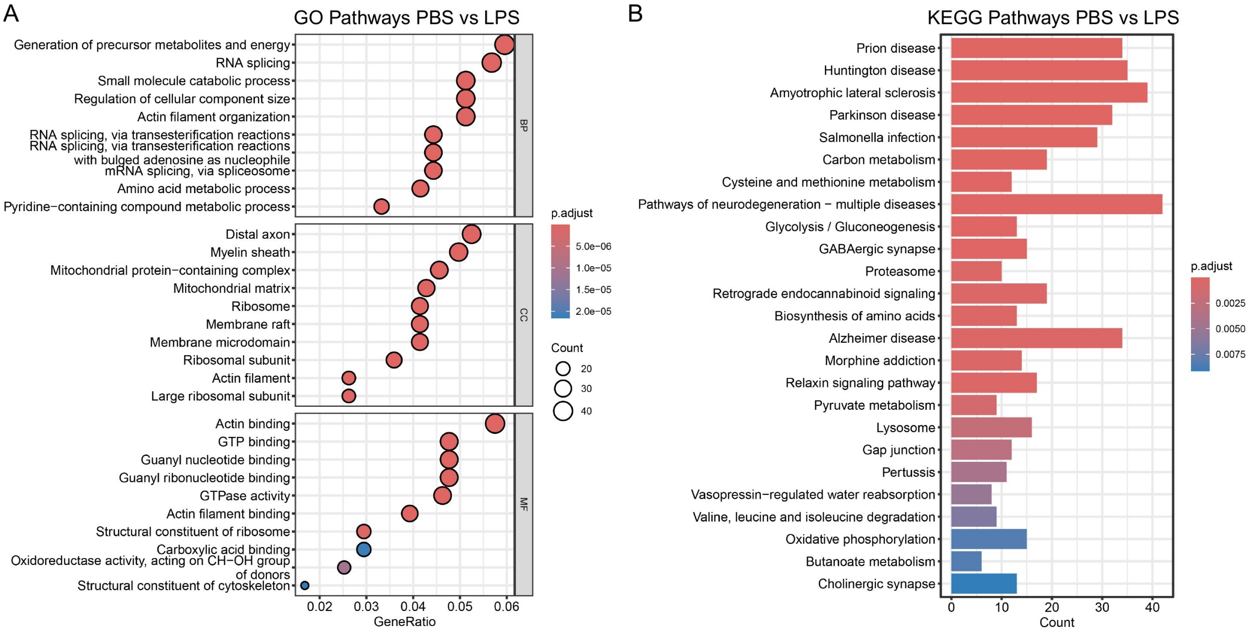


**Supplementary Figure 5. GO term and KEGG pathway enrichment in the cortex of LPS-treated MBP-hαSyn mice.** Enrichment analysis of proteins differentially abundant in the cortex of LPS-treated mice compared with PBS-treated mice, evaluated against a background of all proteins quantified in the dataset. (A) Dot plot of enriched GO terms (biological process, cellular component and molecular function); the x-axis shows gene ratio, dot size indicates gene count and color indicates the adjusted p-value. (B) Bar chart of enriched KEGG pathways among upregulated differentially abundant proteins; bar length indicates gene count and color indicates the adjusted p-value. Enrichment was assessed by over-representation analysis (clusterProfiler enrichGO for GO terms and enrichKEGG for KEGG pathways, hypergeometric test) using the mouse annotation package org.Mm.eg.db, against a background of all proteins quantified in the dataset, with Benjamini-Hochberg correction (adjusted $p < 0.05$). Differentially abundant proteins were identified from the cortex of PBS-treated ($n = 7$) and LPS-treated ($n = 9$) mice. Created in BioRender. https://BioRender.com/axjd489

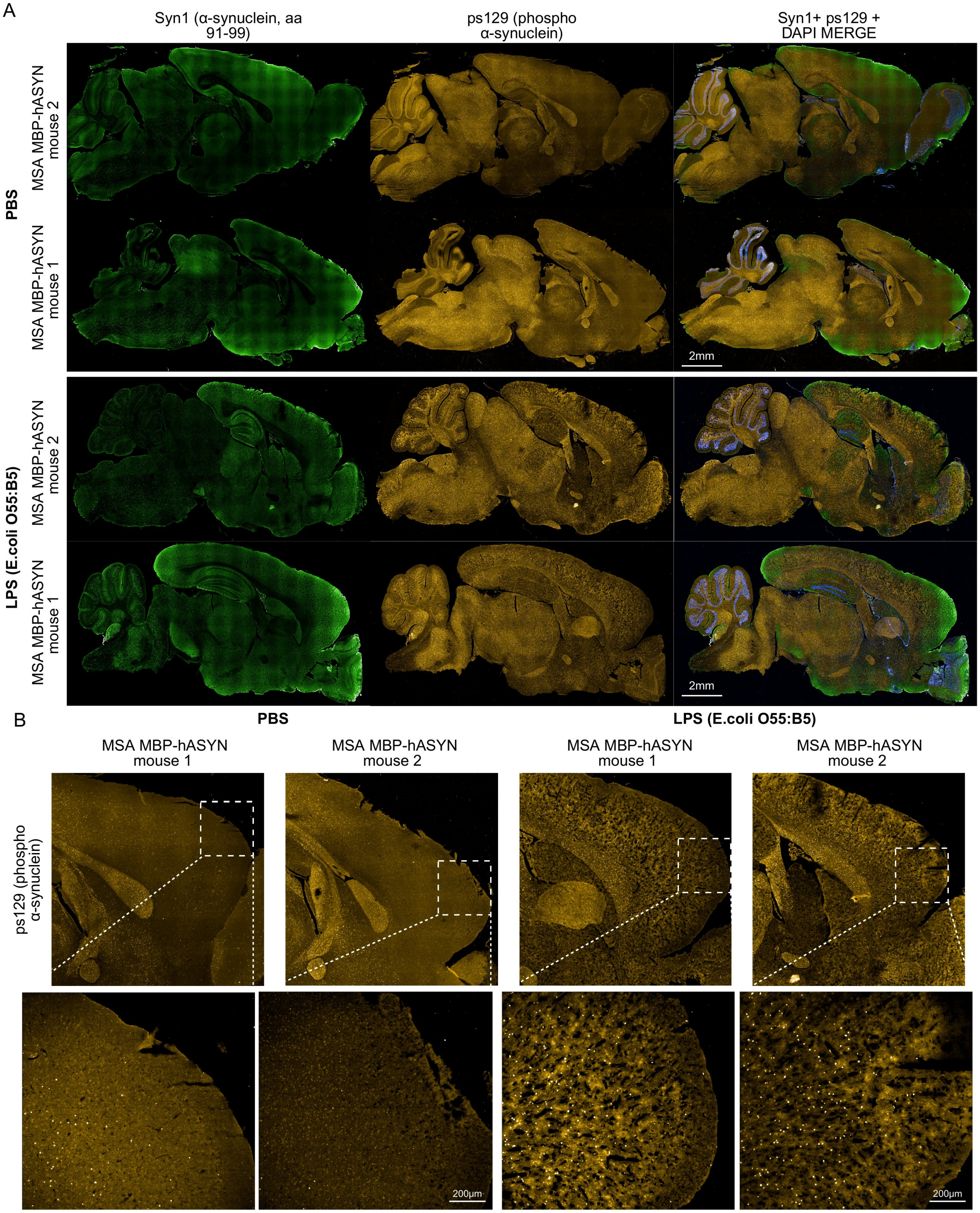



**Supplementary Figure 6. Systemic inflammation enhances α-synuclein pathology in the prefrontal cortex of MBP-hαSyn mice.** (A) Representative sagittal brain sections from two PBS-treated and two LPS-treated 6-month-old MBP-hαSyn mice stained for α-synuclein (Syn1, aa 91–

99; green), phosphorylated α-synuclein (pS129, yellow), and nuclei (DAPI, blue). (B) Higher-magnification images of the frontal cortex showing pS129 immunoreactivity; boxed regions are shown enlarged below. Both treatment groups displayed pS129 staining, but LPS-treated mice showed markedly increased pS129 puncta extending into the prefrontal cortex, appearing as bright white puncta. Images are representative; comparisons are qualitative. Scale bars = 2 mm (A) and 200 µm (B). Created in BioRender. https://BioRender.com/axjd489

#### Supplementary Table 1 – Patient Sample Details

| Sample ID | Biobank | PMI | Age | Sex | Brain Region | Neuropathology |
| --- | --- | --- | --- | --- | --- | --- |
| CT1.1 | Harvard/McLean Hospital | 23.5 | 71 | Male | Cortex | 1. Neurofibrillary degeneration, Braak and Braak stage I. 2. Small vessel cerebrovascular disease with atherosclerosis, arteriosclerosis, arteriolosclerosis, and a lacune in the hippocampus. 3. Autolysis, moderate, with mild acute ischemia. |
| CT1.2 | Harvard/McLean Hospital | 19.22 | 63 | Male | Cortex | 1. Neurofibrillary degeneration, Braak and Braak stage I, with non-neuritic neocortical amyloid plaques. 2. Arteriosclerosis, neostriatum. 3. Vasculitis (lipohyalinosis), arteriole in globus pallidus. |
| CT1.3 | Harvard/McLean Hospital | 17.65 | 68 | Male | Cortex | 1. Central pontine hemorrhage, acute. 2. Atherosclerosis, severe and arteriosclerosis. 3. Neurofibrillary degeneration, Braak stage I, with non-neuritic neocortical amyloid plaques and amyloid angiopathy. |
| CT2.1 | Harvard/McLean Hospital | 24.17 | 53 | Male | Cortex | 1. Neurofibrillary degeneration, Braak and Braak stage I. 2. Mild arteriosclerosis, basal ganglia. |
| CT2.2 | Harvard/McLean Hospital | 22.6 | 59 | Male | Cortex | 1. Mild arteriosclerosis. 2. Acute microinfarct, head of caudate nucleus. 3. Ischemia, neurons of Sommer's sector, hippocampus. 4. Sparse non-neuritic amyloid plaques, cerebral neocortex. |
| CT2.3 | Harvard/McLean Hospital | 21.13 | 69 | Male | Cortex | 1. No Neuropathological abnormality |
| CT3.1 | Harvard/McLean Hospital | 24.13 | 50 | Male | Cortex | 1. Neurofibrillary tangle, basal nucleus of Meynert, Braak stage I. |
| CT3.2 | Harvard/McLean Hospital | 26.3 | 58 | Male | Cortex | 1. Neurofibrillary degeneration, Braak and Braak stage I, with non-neuritic neocortical amyloid plaques. 2. Atherosclerosis and arteriosclerosis. |
| CT3.3 | Harvard/McLean Hospital | 22 | 71 | Female | Cortex | 1. Neurofibrillary tangles, Braak stage I. 2. Atherosclerosis, severe, and mild arteriosclerosis. |
| CT4.1 | Harvard/McLean Hospital | 23.58 | 63 | Female | Cortex | 1. Neurofibrillary degeneration, Braak and Braak stage I, with rare to sparse non-neuritic neocortical amyloid plaques. 2. Atherosclerosis and arteriosclerosis. |
| CT4.2 | Harvard/McLean Hospital | 22.93 | 79 | Male | Cortex | 1. Neurofibrillary degeneration, Braak and Braak stage I. 2. Atherosclerosis and arteriosclerosis, and a possible microinfarct in the nucleus accumbens |
| CT4.3 | Harvard/McLean Hospital | 11.02 | 55 | Male | Cortex | 1. No neuropathological abnormality. 2. Acute hypoxic/ischemic encephalopathy. 3. cerebral arteriolosclerosis, mild to moderate. |
| CT5.1 | Harvard/McLean Hospital | 28.12 | 56 | Male | Cortex | 1. No neuropathological abnormality. 2. Cerebral arteriolosclerosis, mild to moderate. 3. Acute anoxic/hypoxic encephalopathy. |
| CT5.2 | Harvard/McLean Hospital | 18.30 | 80 | Male | Cortex | 1. Demyelinated plaque, white matter adjacent to lateral ventricle. 2. Neurofibrillary degeneration, Braak stage I. 3. Atherosclerosis and arteriosclerosis. |

| | | | | | | |
|---|---|---|---|---|---|---|
| CT5.3 | Harvard/McLean Hospital | 25.23 | 77 | Male | Cortex | 1. Neurofibrillary degeneration, Braak stage II, with non-neuritic amyloid plaques |
| CT6.1 | Harvard/McLean Hospital | 20.85 | 66 | Male | Cortex | 1. Argyrophilic grain disease, mild. 2. Neurofibrillary degeneration, Braak and Braak stage I, with rare non-neuritic neocortical amyloid plaques. 3. Arteriosclerosis, mild. |
| CT6.2 | Harvard/McLean Hospital | 19.30 | 73 | Male | Cortex | 1. Purkinje cell loss, cerebellar cortex, with neuron loss in inferior olive (history of epilepsy). 2. Neurofibrillary degeneration, Braak stage I. 3. Atherosclerosis and arteriosclerosis. |
| CT6.3 | Harvard/McLean Hospital | 28.07 | 58 | Male | Cortex | 1. Neurofibrillary degeneration, early Braak and Braak stage I, with non-neuritic neocortical amyloid plaques and rare amyloid angiopathy. 2. Severe autolytic changes |
| CT6.4 | Harvard/McLean Hospital | 6.17 | 100 | Male | Cortex | 1. Neurofibrillary degeneration, Braak and Braak stage II, with mild amyloid angiopathy. 2. Mild neuron loss, without neurofibrillary tangles, locus coeruleus. 3. Small vessel cerebrovascular disease with atherosclerosis, arteriolosclerosis. |
| CT7.2 | Harvard/McLean Hospital | 20.3 | 71 | Female | Cortex | 1. Cerebrovascular disease, with severe atherosclerosis, mild to moderate arteriosclerosis, and recent hemorrhagic infarcts in cerebral white matter and cerebellar cortex. 2. Neurofibrillary tangles, Braak stage I |
| CT7.3 | Harvard/McLean Hospital | 29.18 | 86 | Female | Cortex | 1. Mild small vessel cerebrovascular disease with atherosclerosis, arteriosclerosis, arteriolosclerosis, a microinfarct in the putamen, and mineralization of blood vessel walls in the globus pallidus, dentate gyrus, and cerebellar white matter. |
| CT7.4 | Harvard/McLean Hospital | 24.35 | 63 | Male | Cortex | 1. Neurofibrillary degeneration, Braak stage I. 2. Atherosclerosis and arteriosclerosis. |
| CT7.5 | Harvard/McLean Hospital | 29.63 | 92 | Female | Cortex | 1. Small vessel cerebrovascular disease with atherosclerosis, arteriosclerosis, arteriolosclerosis, cribriform state in superior neostriatum, globus pallidus and thalamus, small remote infarcts in temporal cortex and rostral caudate nucleus and microinfarcts. |
| CT7.6 | Harvard/McLean Hospital | 28.15 | 60 | Female | Cortex | 1. Neurofibrillary degeneration, Braak and Braak early stage I, with moderate non-neuritic neocortical amyloid plaques. 2. Atherosclerosis and arteriosclerosis. |
| CT8.1 | Harvard/McLean Hospital | 14.55 | 77 | Male | Cortex | 1. Neurofibrillary degeneration, Braak and Braak stage II, with non-neuritic neocortical amyloid plaques. 2. Atherosclerosis and arteriosclerosis. |
| CT8.2 | Harvard/McLean Hospital | 25.85 | 95 | Female | Cortex | Cerebrovascular disease: - remote microinfarcts - moderate atherosclerosis - moderate arteriosclerosis Hippocampal sclerosis. Neurofibrillary tangles, Braak and Braak stage II. |
| CT8.3 | Harvard/McLean Hospital | 30.6 | 85 | Female | Cortex | No diagnostic abnormalities Comment: This was an 85 year old woman with a history of lung cancer. There was no evidence of metastatic disease to the brain |
| CT8.4 | Harvard/McLean Hospital | 18 | 93 | Female | Cortex | 1. Neurofibrillary degeneration, Braak and Braak stage I. 2. Atherosclerosis and arteriosclerosis, with periarterial neuron loss in neostriatum |
| MSA1.1 | Harvard/McLean Hospital | 18.3 | 76 | Male | Cortex & Cerebellum | 1. Multiple system atrophy (striatonigral degeneration type), severe. 2. Neurofibrillary degeneration, Braak and Braak stage 1. 3. Small vessel cerebrovascular disease with atherosclerosis, arteriosclerosis, arteriolosclerosis, and small remote microinfarcts in the prefrontal cortex, and cerebellar cortex. |
| MSA1.2 | Harvard/McLean Hospital | 30.02 | 65 | Female | Cortex & Cerebellum | 1. Multiple system atrophy, severe, with characteristics of both striatonigral degeneration and olivo-ponto-cerebellar atrophy. 2. Non-neuritic amyloid, plaques, neocortex. |
| MSA1.3 | Harvard/McLean Hospital | 14.75 | 74 | Female | Cortex & Cerebellum | 1. Multiple system atrophy (striatonigral degeneration). 2. Neurofibrillary degeneration, Braak stage II, with amyloid plaques and amyloid angiopathy. |
| MSA2.1 | Harvard/McLean Hospital | 24.91 | 76 | Male | Cortex & Cerebellum | 1. Multiple system atrophy, striatonigral degeneration type, moderate. 2. Alzheimer disease, early Braak stage IV, with amyloid angiopathy. 3. Expanded lateral ventricles. 4. Arteriosclerosis. |

| | | | | | | |
| --- | --- | --- | --- | --- | --- | --- |
| MSA2.2 | Harvard/McLean Hospital | 25.33 | 81 | Female | Cortex & Cerebellum | 1. Multiple system atrophy, predominantly striatonigral degeneration type. 2. Neurofibrillary degeneration, Braak and Braak stage II, with non-neuritic and neuritic neocortical amyloid plaques and rare amyloid angiopathy. 3. Atherosclerosis, cerebral arteries |
| MSA2.3 | Harvard/McLean Hospital | 9.92 | 75 | Male | Cortex & Cerebellum | 1. Multiple system atrophy (striatonigral degeneration). 2. Neurofibrillary degeneration, Braak stage II. 3. Atherosclerosis, cerebral arteries. |
| MSA3.1 | Harvard/McLean Hospital | 28.25 | 69 | Female | Cortex & Cerebellum | 1. Multiple system atrophy, advanced, combined striatonigral and olivopontocerebellar types. 2. Multiple microscopic foci of demyelination and necrosis in white matter. 3. Neurofibrillary degeneration, Braak stage I, with rare non-neuritic neocortical amyloid plaques, and mild amyloid angiopathy. 4. Atherosclerosis and arteriosclerosis. |
| MSA3.2 | Harvard/McLean Hospital | 13 | 65 | Female | Cortex & Cerebellum | 1. Multiple system atrophy, severe, with features of olivopontocerebellar (MSA-c) and striatonigral (MSA-P) variants. 2. Neurofibrillary degeneration, Braak and Braak stage I. |
| MSA3.3 | Harvard/McLean Hospital | 16.28 | 61 | Female | Cortex & Cerebellum | 1. Multiple system atrophy, severe. 2. Small vessel cerebrovascular disease with atherosclerosis, arteriolosclerosis, and remote lacunes in middle frontal gyrus white matter, dorsal head of caudate nucleus, external segment of globus pallidus, and thalamus. |
| MSA4.1 | Harvard/McLean Hospital | 18.58 | 80 | Female | Cortex & Cerebellum | 1. Multiple system atrophy, striatonigral degeneration variant, early. 2. Neurofibrillary degeneration, Braak stage II, with non-neuritic neocortical amyloid plaques and amyloid angiopathy. 3. Small vessel cerebrovascular disease with atherosclerosis, arteriosclerosis, arteriolosclerosis, with diffuse myelinated fiber loss, deep frontal white matter, and microinfarct in the anterior cortex of the precentral gyrus. |
| MSA4.2 | Harvard/McLean Hospital | 6.5 | 57 | Female | Cortex & Cerebellum | 1. Multiple system atrophy, advanced, with combined features of olivopontocerebellar atrophy and striatonigral degeneration. 2. Neurofibrillary degeneration, Braak and Braak stage I. |
| MSA4.3 | Harvard/McLean Hospital | 24.33 | 71 | Female | Cortex & Cerebellum | 1. Multiple system atrophy, striatonigral degeneration type I. 2. Neurofibrillary degeneration, Braak and Braak stage I. 3. Mild arteriosclerosis. |
| MSA5.1 | Harvard/McLean Hospital | 27.75 | 64 | Female | Cortex & Cerebellum | 1. Multiple system atrophy, striatonigral degeneration type. 2. Neurofibrillary degeneration, Braak stage I. 3. Arteriosclerosis. |
| MSA5.2 | Harvard/McLean Hospital | 16.82 | 70 | Female | Cortex & Cerebellum | 1. Multiple system atrophy, striatonigral degeneration type. 2. Neurofibrillary degeneration, Braak and Braak stage I, with non-neuritic neocortical amyloid plaques. 3. Atherosclerosis and arteriosclerosis. |
| MSA5.3 | Harvard/McLean Hospital | 25.15 | 72 | Female | Cortex & Cerebellum | 1. Multiple system atrophy, striatonigral degeneration type. 2. Atherosclerosis and arteriosclerosis. |
| MSA6.1 | Harvard/McLean Hospital | 5.75 | 68 | Male | Cortex & Cerebellum | Multiple system atrophy: Striato-nigral-olivo-ponto-cerebellar atrophy with glial cytoplasmic inclusions (see note). Note: The findings in this brain are typical of those characteristically found in 'multiple system atrophy (MSA) with glial cytoplasmic inclusions'. |
| MSA6.2 | Harvard/McLean Hospital | 24.25 | 77 | Male | Cortex & Cerebellum | 1. Multiple system atrophy (striatonigral degeneration), early to intermediate stage. 2. Small vessel cerebrovascular disease with atherosclerosis, arteriosclerosis, arteriolosclerosis, and two microinfarcts in the hippocampus. 3. Neurofibrillary degeneration, Braak stage II, with non-neuritic amyloid plaques in neocortex. 4. Artery wall mineral deposits, arteries of frontal white matter, putamen, globus pallidus, dentate gyrus, and cerebral peduncle. |

### Supplementary Table 2 – Primary Antibodies

| Antibody | Target | Catalog No. | Dilution | Application |
| --- | --- | --- | --- | --- |
| LB509 | α-synuclein (a.a. 115-122) | Sigma/Millipore cat#MABN824 | 1:4000 | Human IHC |
| pS129 | Phosphorylated α-synuclein (Ser129) | Abcam cat#Ab51253 | 1:1000/1:100/1:200 | Human IHC/ Cell IFF/ Mouse IFF |
| p62/SQSTM1 | Sequestosome 1 protein | Proteintech cat#18420-1-AP | 1:2000 | Human IHC |
| Ubiquitin clone FK2 | Anti-ubiquitinylated proteins | Millipore Sigma cat#04-263 | 1:200/1:100 | Human IHC/ Cell IFF |
| Syn1 | α-synuclein (a.a. 91-99) | BD Biosciences cat#610787 | 1:100/1:200 | Cell IFF/ Mouse IFF |
